# Long-Term Seaweed Supplementation Sustains Methane Mitigation in Cattle

**DOI:** 10.64898/2026.12.21.775922

**Authors:** Paulo Meo-Filho, Ming Yan, John F. Ramirez-Agudelo, Saumya Wickramasinghe, Matthias Hess, Rohan Sachdeva, Ermias Kebreab

## Abstract

Methane inhibitors can substantially reduce enteric emissions, but whether early life exposure establishes lasting suppression, and how the rumen accommodates hydrogen no longer consumed by methanogens, remain unresolved. We followed 24 Holstein steers assigned to no supplementation, bromoform-containing additive supplementation during early life (through day 85), or sustained supplementation from day 66 until slaughter. Repeated measurements of gas emissions, feed intake, growth, and rumen fermentation were integrated with 117 metagenomes collected at five developmental stages. During finishing, sustained supplementation reduced methane production, yield, and intensity by 65.7%, 64%, and 65.8%, respectively, relative to the control group, while increasing hydrogen production by 469%. Although average daily gain did not differ among treatments, sustained supplementation improved feed conversion ratio by 5.7% compared with the control group (*P* = 0.034), primarily driven by numerically lower dry matter intake. Finishing-stage acetate concentration and the acetate:propionate ratio declined, but propionate concentration did not increase. Metagenomic analyses identified stage-dependent reductions in methanogenic archaea and methanogenesis genes, without detectable increases in the proportion of the community encoding alternative hydrogen sinks. Early life-only supplementation reduced finishing methane production by 18.7%, but not methane yield or intensity, and archaeal differences disappeared after withdrawal. Thus, sustained inhibition was associated with strong methane suppression and increased hydrogen release, whereas exposure during early life alone did not establish a persistent low-methane phenotype.

**Significance Statement:** Enteric methane mitigation has shown considerable promise in short-term cattle studies, but whether substantial reductions can be maintained throughout an animal’s productive life remains uncertain. We followed cattle from postweaning (early life) to slaughter to evaluate the effects of sustained supplementation with a bromoform-containing feed additive. Continued supplementation substantially reduced methane emissions, particularly during finishing, without compromising growth and with modest improvements in overall feed conversion. In contrast, supplementation restricted to early life did not establish a persistent low-methane phenotype. These findings provide important evidence for the feasibility of sustained enteric methane mitigation across multiple stages of cattle production.

## Introduction

Methane (CH_4_) mitigation is essential for slowing global warming and livestock production represents one of the largest opportunities for reducing anthropogenic methane emissions (1). The global cattle population exceeds 1.5 billion animals (2), and livestock production, including enteric fermentation and manure management, accounts for approximately 32% of human-induced methane emissions (1, 3). Cattle alone contribute approximately three-quarters of global enteric methane emissions from ruminants (3). Given the scale of cattle production worldwide, effective strategies for reducing enteric methane from cattle could make an important contribution to global climate mitigation while supporting the continued production of milk and meat for a growing population. However, realizing this potential requires interventions that can deliver substantial and sustained methane reductions under practical production conditions.

Enteric CH_4_ also represents a loss of dietary energy that could otherwise contribute to animal production (4). Reducing these emissions is an important component of efforts to lower the climate impact of livestock production while maintaining its contribution to global food security. In the rumen, hydrogenotrophic methanogens constitute the major hydrogen (H_2_) sink, and feed additives that inhibit ruminal methanogenesis can produce substantial reductions in methane emissions (4–9). However, translating these reductions into meaningful climate benefits at scale requires interventions that remain effective over the extended periods during which cattle are raised. A central question therefore remains unresolved: can methane suppression be sustained over the many months that cattle grow and transition from milk and starter feeds to forage-based growing diets and high-concentrate finishing rations? Efficacy demonstrated in short-term feeding trials may not predict responses across the production cycle, as dietary composition, rumen microbial communities, and additive exposure change over time (10). Longitudinal studies are therefore needed to evaluate the durability of methane mitigation under these changing conditions.

Seaweed-derived, bromoform-containing feed ingredients have produced some of the largest reported reductions in enteric methane from cattle, although responses differ with dose, formulation, feeding system, and diet (5, 11–15). Bromoform is thought to interfere with methanogenesis, potentially at or near its terminal enzymatic steps, but its precise action on the holistic rumen microbiome remains incompletely resolved (5, 9, 16). Existing studies establish substantial mitigation potential during particular production stages; they provide less evidence about prolonged, continuous supplementation across successive stages of growth. This distinction matters because practical mitigation requires not only a large initial response but also a durable response without adverse consequences for feed intake or animal growth.

A related and important question is whether intervention early in life can reduce methane emissions after supplementation ends. The developing rumen microbiome undergoes substantial change during early life when the rumen develops and may be especially responsive to dietary intervention, but evidence for durable programming is mixed (17–20). Early life supplementation with 3-nitrooxypropanol (3-NOP) was associated with 17.5% lower methane production and 8.7% lower methane yield when the animals were reassessed at 57 to 60 weeks (wk) of age, approximately 10 months (mo) after supplementation ended (17). In contrast, suppression following early life chloroform and 9,10-anthraquinone treatment diminished soon after withdrawal (18). These contrasting results indicate that early exposure cannot be assumed to substitute for continued supplementation. Comparing early life-only and sustained exposure within one longitudinal experiment can help distinguish persistent effects after withdrawal from effects that depend on ongoing treatment.

This longitudinal study evaluated the effects of early-life and sustained bromoform supplementation on methane emissions, hydrogen release, animal performance, rumen fermentation, and microbial community dynamics in cattle followed from the postweaning period to slaughter. We hypothesized that sustained supplementation would maintain substantial methane suppression across successive production stages without adversely affecting animal performance. We further hypothesized that supplementation restricted to early life could produce residual effects on methane emissions after withdrawal.

## Results

Animals were followed through successive feeding stages, including a growing period with high-forage diets (Grower), a transition to higher-concentrate diets (step-up), and a final high-concentrate feeding period before slaughter (Finisher). The primary analyses compared the Grower and Finisher phases, whereas the step-up period was considered an adaptation period. The full Grower analysis included all observations collected during the growing period, encompassing both formulated bromoform concentrations of 16 and 35 mg/kg DM. A sensitivity analysis was also performed using only Grower observations collected after the supplemented feeds reached 35 mg/kg DM (restricted Grower).

### Enteric gas emissions

The effect of supplementation on methane emissions differed between the Grower and Finisher phases (treatment × phase: CH_4_ production, *P* < 0.001; yield, *P* = 0.002; intensity, *P* < 0.001; Table 1). During the growth phase, steers belonging to the long-term group emitted 111 g CH_4_/d, a 15.9% reduction, compared with 132 g/d emitted by the steers in the control group (*P* = 0.048). Restricting the Grower analysis to the period after supplemented diets reached 35 mg bromoform/kg dry matter (DM) yielded a similar reduction of 17.0% (117 versus 141 g/d; *P* = 0.031). Neither methane yield nor CH_4_ intensity differed among treatments during the full or restricted Grower periods.

**Table 1.** Enteric CH_4_, CO_2_ and H_2_ emissions of steers without bromoform (Control) or supplemented with bromoform from the first days of life to 85 d of age (Short-term) or from 66 d of age to slaughter (Long-term) by phase (least squares means).

|  | Treatment |  |  |  | *P*-value |  |  | Contrast, *P*-value<sup>2</sup> |  |  |
| Item | Control | Short-term | Long-term | SEM<sup>1</sup> | Treatment | Phase | Treatment × phase | S vs C | L vs C | L vs S |
|---|---|---|---|---|---|---|---|---|---|---|
| CH<sub>4</sub> production, g/d |  |  |  |  | <0.001 | <0.001 | <0.001 |  |  |  |
| Grower | 132<sup>a</sup> | 121<sup>ab</sup> | 111<sup>b</sup> | 5.94 |  |  |  | 0.378 | 0.048 | 0.487 |
| Grower (35 mg/kg only)<sup>3</sup> | 141<sup>a</sup> | 129<sup>ab</sup> | 117<sup>b</sup> | 6.10 |  |  |  | 0.380 | 0.031 | 0.370 |
| Finisher | 134<sup>a</sup> | 109<sup>b</sup> | 46.0<sup>c</sup> | 6.60 |  |  |  | 0.028 | <0.001 | <0.001 |
| CH<sub>4</sub> yield, g/kg of DMI |  |  |  |  | <0.001 | <0.001 | 0.002 |  |  |  |
| Grower | 28.1 | 27.0 | 25.9 | 1.24 |  |  |  | 0.778 | 0.414 | 0.808 |
| Grower (35 mg/kg only) | 28.5 | 27.2 | 25.9 | 1.26 |  |  |  | 0.747 | 0.348 | 0.765 |
| Finisher | 14.0<sup>a</sup> | 11.8<sup>a</sup> | 5.04<sup>b</sup> | 0.673 |  |  |  | 0.085 | <0.001 | <0.001 |
| CH<sub>4</sub> intensity, g/kg of ADG |  |  |  |  | <0.001 | <0.001 | <0.001 |  |  |  |
| Grower | 141 | 133 | 127 | 5.43 |  |  |  | 0.571 | 0.178 | 0.698 |
| Grower (35 mg/kg only) | 146 | 137 | 133 | 5.65 |  |  |  | 0.515 | 0.275 | 0.890 |
| Finisher | 94.1<sup>a</sup> | 84.4<sup>a</sup> | 32.1<sup>b</sup> | 6.13 |  |  |  | 0.477 | <0.001 | <0.001 |
| CO<sub>2</sub> production, g/d |  |  |  |  | 0.641 | <0.001 | 0.425 |  |  |  |
| Grower | 4177 | 3996 | 3958 | 213 |  |  |  | 0.823 | 0.752 | 0.991 |
| Grower (35 mg/kg only) | 4400 | 4216 | 4114 | 220 |  |  |  | 0.827 | 0.635 | 0.942 |
| Finisher | 8390 | 8029 | 8326 | 226 |  |  |  | 0.499 | 0.975 | 0.617 |
| H<sub>2</sub> production, g/d |  |  |  |  | <0.001 | <0.001 | <0.001 |  |  |  |
| Grower | 0.743<sup>b</sup> | 0.811<sup>b</sup> | 1.75<sup>a</sup> | 0.149 |  |  |  | 0.945 | <0.001 | 0.002 |
| Grower (35 mg/kg only) | 0.793<sup>b</sup> | 0.856<sup>b</sup> | 1.79<sup>a</sup> | 0.146 |  |  |  | 0.951 | <0.001 | 0.001 |
| Finisher | 1.37<sup>b</sup> | 0.984<sup>b</sup> | 7.79<sup>a</sup> | 0.420 |  |  |  | 0.780 | <0.001 | <0.001 |

<sup>1</sup>Largest SE of the 3 means in the row.
<sup>2</sup>Tukey-adjusted P-value of the pairwise comparison within the phase. C, Control; S, Short-term; L, Long-term.
<sup>3</sup>Second fit of the same model, with the Grower restricted to its days from the date the feeds reached 35 mg/kg.
<sup>a-c</sup>Within a row, means without a common superscript differ (Tukey-adjusted P ≤ 0.05).

Methane suppression was substantially greater during finishing. Long-term supplementation reduced CH_4_ production by 65.7% relative to Control (46.0 versus 134 g/d; *P* < 0.001) and by 58.3% relative to Short-term supplementation (109 g/d; *P* < 0.001). Methane yield and intensity were also lower in Long-term than Control steers, by 64.0% and 65.8%, respectively (both *P* < 0.001), and lower than in Short-term steers (both *P* < 0.001). Short-term steers emitted 18.7% less CH_4_ per day than Control steers during finishing (109 versus 134 g/d; *P* = 0.028), but methane yield (*P* = 0.085) and intensity (*P* = 0.477) did not differ significantly between these groups.

Carbon dioxide (CO_2_) emissions increased from growing to finishing (*P* < 0.001), without a treatment effect (*P* = 0.641) or treatment × phase interaction (*P* = 0.425). Hydrogen emissions exhibited treatment, phase, and interaction effects (all *P* < 0.001). During growing, Long-term steers released 1.75 g H_2_/d, compared with 0.743 g/d in Control (*P* < 0.001) and 0.811 g/d in Short-term steers (*P* = 0.002). During finishing, Long-term steers released 7.79 g H2/d, 469% more than Control (1.37 g/d; P < 0.001) and more than Short-term steers (0.984 g/d; P < 0.001). Hydrogen emissions did not differ between Short-term and Control steers in either phase (P ≥ 0.780). Monthly emission trajectories are shown in Fig. 1.

**Figure 1.**
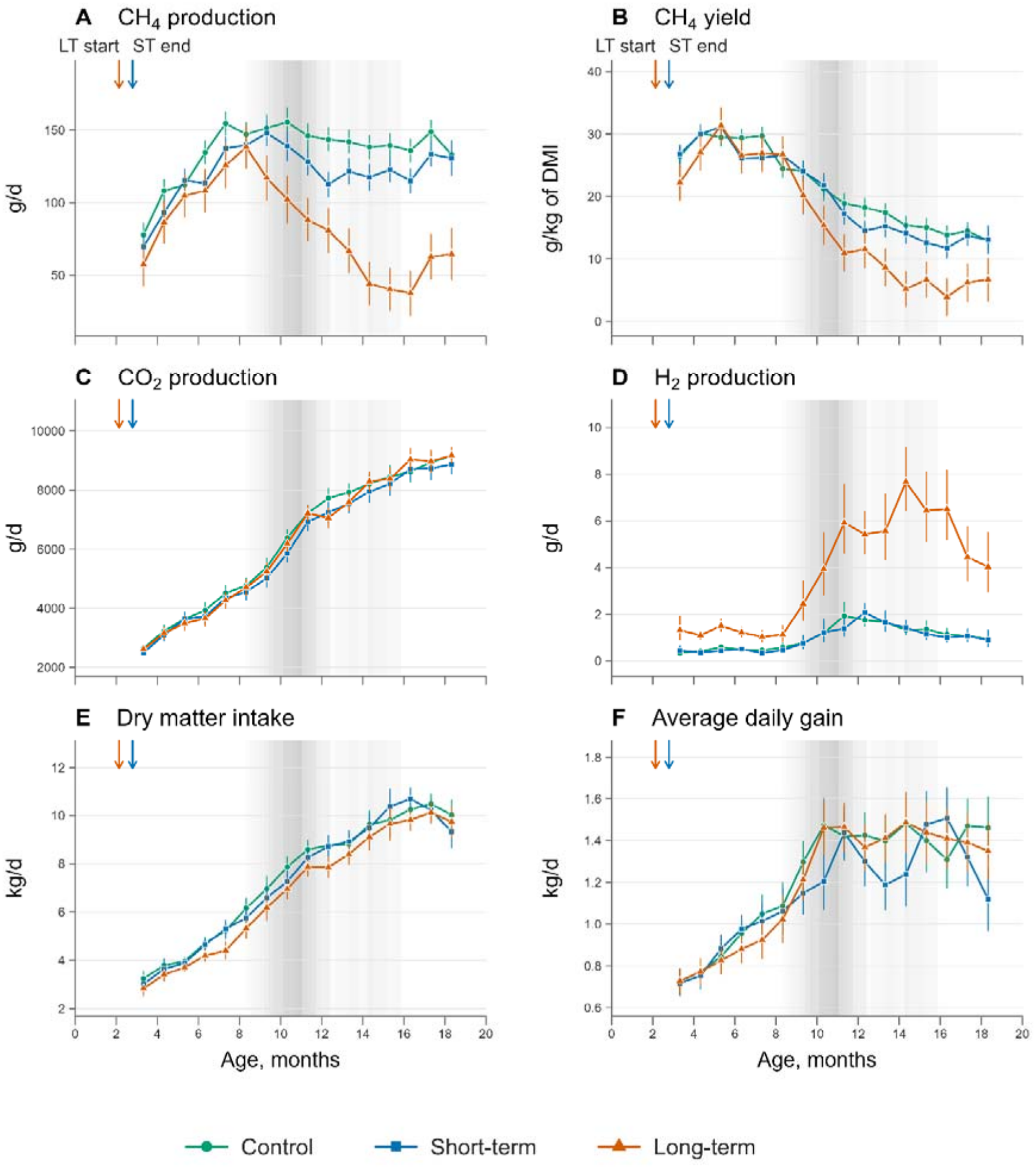
Least squares means (± SE) of (A) CH_4_ production, (B) CH_4_ yield, (C) CO_2_ production, (D) H_2_ production, (E) DMI and (F) average daily gain of steers without bromoform (Control) or supplemented with bromoform from the first days of life to 85 d of age (Short-term) or from 66 d of age to slaughter (Long-term) by month counted from 86 d of age. H_2_ means are back-transformed from the log scale. Gray shading shows the ages at which steers received the step-up rations; darker shading indicates that more steers were receiving these rations. Arrows mark the median ages at the start of Long-term supplementation (LT start) and the end of Short-term supplementation (ST end).

### Feed intake, growth, and feed conversion

Dry matter intake (DMI) and average daily gain (ADG) increased between the Grower and Finisher phases (both *P* < 0.001; Table 2). In the phase-level analysis, neither DMI nor ADG differed among treatments (*P* = 0.214 and *P* = 0.369, respectively), and neither showed a treatment × phase interaction (P = 0.905 and P = 0.218). Within-phase pairwise comparisons were likewise nonsignificant (all P ≥ 0.230). Restricting the Grower analysis to the 35 mg/kg DM supplementation period did not change these conclusions (DMI, P ≥ 0.418; ADG, P ≥ 0.648).

**Table 2.**
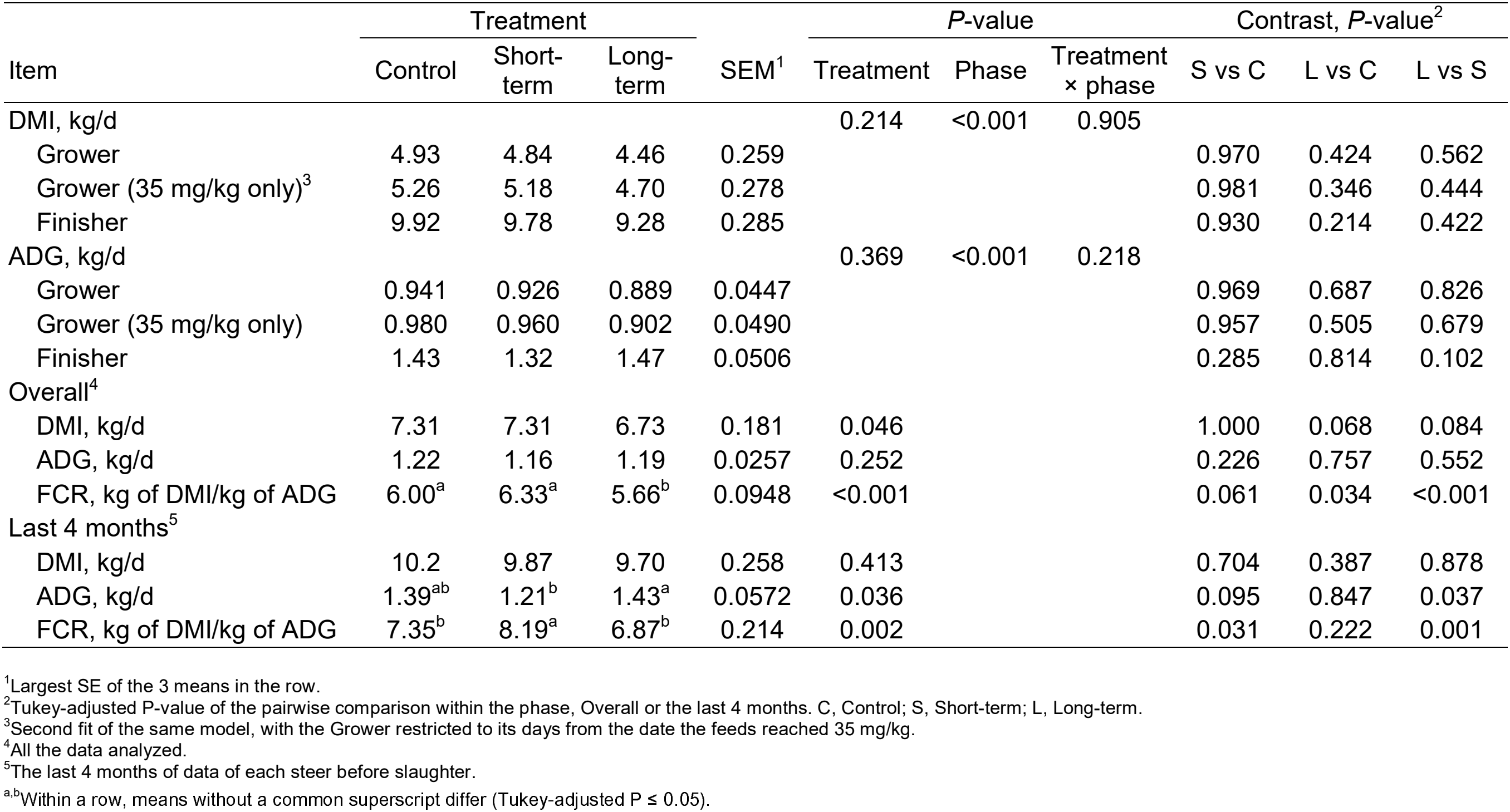
DMI, ADG and feed conversion ratio (FCR) of steers without bromoform (Control) or supplemented with bromoform from the first days of life to 85 d of age (Short-term) or from 66 d of age to slaughter (Long-term) by phase, over all the data analyzed and over the last 4 months of data before slaughter (least squares means).

|  | Treatment |  |  |  | *P*-value |  |  | Contrast, *P*-value<sup>2</sup> |  |  |
| Item | Control | Short-term | Long-term | SEM<sup>1</sup> | Treatment | Phase | Treatment × phase | S vs C | L vs C | L vs S |
|---|---|---|---|---|---|---|---|---|---|---|
| DMI, kg/d |  |  |  |  | 0.214 | <0.001 | 0.905 |  |  |  |
| Grower | 4.93 | 4.84 | 4.46 | 0.259 |  |  |  | 0.970 | 0.424 | 0.562 |
| Grower (35 mg/kg only)<sup>3</sup> | 5.26 | 5.18 | 4.70 | 0.278 |  |  |  | 0.981 | 0.346 | 0.444 |
| Finisher | 9.92 | 9.78 | 9.28 | 0.285 |  |  |  | 0.930 | 0.214 | 0.422 |
| ADG, kg/d |  |  |  |  | 0.369 | <0.001 | 0.218 |  |  |  |
| Grower | 0.941 | 0.926 | 0.889 | 0.0447 |  |  |  | 0.969 | 0.687 | 0.826 |
| Grower (35 mg/kg only) | 0.980 | 0.960 | 0.902 | 0.0490 |  |  |  | 0.957 | 0.505 | 0.679 |
| Finisher | 1.43 | 1.32 | 1.47 | 0.0506 |  |  |  | 0.285 | 0.814 | 0.102 |
| Overall<sup>4</sup> |  |  |  |  |  |  |  |  |  |  |
| DMI, kg/d | 7.31 | 7.31 | 6.73 | 0.181 | 0.046 |  |  | 1.000 | 0.068 | 0.084 |
| ADG, kg/d | 1.22 | 1.16 | 1.19 | 0.0257 | 0.252 |  |  | 0.226 | 0.757 | 0.552 |
| FCR, kg of DMI/kg of ADG | 6.00<sup>a</sup> | 6.33<sup>a</sup> | 5.66<sup>b</sup> | 0.0948 | <0.001 |  |  | 0.061 | 0.034 | <0.001 |
| Last 4 months<sup>5</sup> |  |  |  |  |  |  |  |  |  |  |
| DMI, kg/d | 10.2 | 9.87 | 9.70 | 0.258 | 0.413 |  |  | 0.704 | 0.387 | 0.878 |
| ADG, kg/d | 1.39<sup>ab</sup> | 1.21<sup>b</sup> | 1.43<sup>a</sup> | 0.0572 | 0.036 |  |  | 0.095 | 0.847 | 0.037 |
| FCR, kg of DMI/kg of ADG | 7.35<sup>b</sup> | 8.19<sup>a</sup> | 6.87<sup>b</sup> | 0.214 | 0.002 |  |  | 0.031 | 0.222 | 0.001 |

<sup>1</sup>Largest SE of the 3 means in the row.
<sup>2</sup>Tukey-adjusted P-value of the pairwise comparison within the phase, Overall or the last 4 months. C, Control; S, Short-term; L, Long-term.
<sup>3</sup>Second fit of the same model, with the Grower restricted to its days from the date the feeds reached 35 mg/kg.
<sup>4</sup>All the data analyzed.
<sup>5</sup>The last 4 months of data of each steer before slaughter.
<sup>a,b</sup>Within a row, means without a common superscript differ (Tukey-adjusted P ≤ 0.05).

Across the entire postweaning analysis period (from 86 d of age), treatment affected DMI (*P* = 0.046) and feed conversion ratio (FCR; *P* < 0.001), but not ADG (*P* = 0.252). Although ADG did not differ significantly among treatments, Long-term supplementation improved FCR by 5.7% relative to Control (*P* = 0.034), accompanied by a tendency toward lower DMI (6.73 versus 7.31 kg/d; *P* = 0.068). Long-term steers also had better FCR than Short-term steers (*P* < 0.001), whereas the difference between Control and Short-term approached significance (*P* = 0.061). DMI did not differ between Control and Short-term steers (*P* = 1.000), while Long-term steers tended to have lower DMI than Short-term steers (*P* = 0.084).

During the final 4 months before slaughter, treatment affected ADG (*P* = 0.036) and FCR (*P* = 0.002), but not DMI (*P* = 0.413). Long-term steers had greater ADG than Short-term steers (1.43 vs. 1.21 kg/d; *P* = 0.037) and a lower FCR (6.87 vs. 8.19; *P* = 0.001). Neither ADG nor FCR differed between Long-term and Control steers (*P* = 0.847 and *P* = 0.222, respectively). Compared with Control, Short-term steers tended to have lower ADG (1.21 versus 1.39 kg/d; *P* = 0.095) and had a higher FCR (8.19 versus 7.35; *P* = 0.031). Monthly intake and growth trajectories are presented in Fig. 1; percentage contrasts appear in Fig. S1.

### Rumen fermentation

Rumen volatile fatty acids (VFA) were analyzed as concentrations (mmol/L; Table 3). Total VFA concentration increased from the Grower to the Finisher phase (*P* < 0.001) but was not affected by treatment (*P* = 0.440), and there was no treatment × phase interaction (*P* = 0.125). No within-phase pairwise contrast was significant; during finishing, total VFA tended to be lower in Long-term than Control steers (140 versus 170 mmol/L; *P* = 0.063).

**Table 3.** Rumen VFA concentrations (mmol/L) and acetate-to-propionate ratio of steers without bromoform or supplemented during early life or continuously until slaughter, by production phase (least squares means).

|  | Treatment |  |  |  | *P*-value |  |  | Contrast, *P*-value<sup>3</sup> |  |  |
| Item<sup>1</sup> | Control | Short-term | Long-term | SEM<sup>2</sup> | Treatment | Phase | Treatment × phase | S vs C | L vs C | L vs S |
|---|---|---|---|---|---|---|---|---|---|---|
| Total VFA, mmol/L |  |  |  |  | 0.440 | <0.001 | 0.125 |  |  |  |
| Grower | 112 | 121 | 121 | 8.70 |  |  |  | 0.756 | 0.749 | 1.000 |
| Grower (35 mg/kg only)<sup>4</sup> | 122 | 127 | 127 | 9.49 |  |  |  | 0.924 | 0.917 | 1.000 |
| Finisher | 170 | 145 | 140 | 9.76 |  |  |  | 0.171 | 0.063 | 0.935 |
| Acetate, mmol/L |  |  |  |  | 0.023 | 0.486 | 0.032 |  |  |  |
| Grower | 53.5 | 57.4 | 56.3 | 2.91 |  |  |  | 0.622 | 0.781 | 0.962 |
| Grower (35 mg/kg only) | 58.4 | 62.1 | 60.1 | 3.36 |  |  |  | 0.729 | 0.933 | 0.913 |
| Finisher | 61.3<sup>a</sup> | 55.9<sup>a</sup> | 44.2<sup>b</sup> | 3.24 |  |  |  | 0.441 | <0.001 | 0.034 |
| Propionate, mmol/L |  |  |  |  | 0.408 | <0.001 | 0.150 |  |  |  |
| Grower | 27.7 | 29.5 | 31.4 | 1.96 |  |  |  | 0.797 | 0.396 | 0.765 |
| Grower (35 mg/kg only) | 29.5 | 31.2 | 32.4 | 3.98 |  |  |  | 0.948 | 0.866 | 0.978 |
| Finisher | 72.6 | 59.6 | 58.6 | 6.57 |  |  |  | 0.349 | 0.258 | 0.992 |
| Butyrate, mmol/L |  |  |  |  | 0.284 | 0.029 | 0.113 |  |  |  |
| Grower | 18.9 | 20.1 | 21.0 | 1.61 |  |  |  | 0.874 | 0.643 | 0.913 |
| Grower (35 mg/kg only) | 20.4 | 21.1 | 21.8 | 1.77 |  |  |  | 0.952 | 0.842 | 0.963 |
| Finisher | 20.0<sup>a</sup> | 13.8<sup>b</sup> | 15.6<sup>ab</sup> | 1.80 |  |  |  | 0.044 | 0.143 | 0.747 |
| Valerate, mmol/L |  |  |  |  | 0.958 | 0.002 | 0.800 |  |  |  |
| Grower | 3.17 | 3.45 | 3.35 | 0.694 |  |  |  | 0.958 | 0.983 | 0.994 |
| Grower (35 mg/kg only) | 3.41 | 2.84 | 3.39 | 0.424 |  |  |  | 0.614 | 0.999 | 0.641 |
| Finisher | 5.61 | 5.25 | 5.01 | 0.776 |  |  |  | 0.936 | 0.815 | 0.973 |
| Isobutyrate + isovalerate, mmol/L |  |  |  |  | 0.012 | 0.002 | 0.003 |  |  |  |
| Grower | 9.01 | 9.60 | 8.71 | 0.665 |  |  |  | 0.813 | 0.944 | 0.625 |
| Grower (35 mg/kg only) | 9.97 | 9.51 | 9.37 | 0.707 |  |  |  | 0.893 | 0.824 | 0.989 |
| Finisher | 11.6<sup>b</sup> | 8.90<sup>b</sup> | 17.8<sup>a</sup> | 1.58 |  |  |  | 0.431 | 0.025 | 0.004 |
| Acetate:propionate |  |  |  |  | 0.008 | <0.001 | 0.564 |  |  |  |
| Grower | 1.82<sup>ab</sup> | 1.86<sup>a</sup> | 1.68<sup>b</sup> | 0.0497 |  |  |  | 0.869 | 0.115 | 0.041 |
| Grower (35 mg/kg only) | 1.90<sup>ab</sup> | 1.97<sup>a</sup> | 1.78<sup>b</sup> | 0.0530 |  |  |  | 0.586 | 0.280 | 0.044 |
| Finisher | 1.11<sup>a</sup> | 1.06<sup>ab</sup> | 0.877<sup>b</sup> | 0.0555 |  |  |  | 0.807 | 0.009 | 0.059 |

<sup>1</sup>Each acid was averaged over all samples (an acid not detected counted as zero) and analyzed with its own model. Total VFA, the sum of the 6 acids. Acetate:propionate was calculated for each sample and averaged in the same way; it is the mean of the sample ratios, not the ratio of the mean concentrations of acetate and propionate.
<sup>2</sup>Largest SE of the 3 means in the row.
<sup>3</sup>Tukey-adjusted P-value of the pairwise comparison within the phase. C, Control; S, Short-term; L, Long-term.
<sup>4</sup>Second fit of the same model, with the Grower restricted to its days from the date the feeds reached 35 mg/kg.
<sup>a,b</sup>Within a row, means without a common superscript differ (Tukey-adjusted P ≤ 0.05).

Acetate concentration differed by treatment (*P* = 0.023), with a treatment × phase interaction (*P* = 0.032). No treatment differences were detected during growing, including the restricted Grower analysis. During finishing, acetate was lower in Long-term steers (44.2 mmol/L) than in Control (61.3 mmol/L; *P* < 0.001) or Short-term steers (55.9 mmol/L; *P* = 0.034). Propionate increased between phases (*P* < 0.001) but was not affected by treatment (*P* = 0.408) or the treatment × phase interaction (*P* = 0.150).

Butyrate concentration was affected by phase (*P* = 0.029), but not by treatment (*P* = 0.284) or the treatment × phase interaction (*P* = 0.113). During finishing, butyrate concentration was lower in Short-term than Control steers (13.8 vs. 20.0 mmol/L; *P* = 0.044), whereas Long-term did not differ from either group. Valerate concentration was affected by phase (*P* = 0.002), but not by treatment or the interaction.

Branched-chain VFA (isobutyrate and isovalerate) concentrations showed treatment (P = 0.012), phase (P = 0.002), and treatment × phase effects (P = 0.003).. During finishing, branched-chain VFA concentrations were greater in Long-term steers than in Control and Short-term steers (17.8 vs. 11.6 and 8.90 mmol/L; *P* = 0.025 and *P* = 0.004, respectively). The acetate:propionate ratio differed by treatment (*P* = 0.008) and phase (*P* < 0.001), without an interaction (*P* = 0.564). The ratio was lower in Long-term than Short-term steers during growing (1.68 versus 1.86; *P* = 0.041) and the restricted Grower period (1.78 versus 1.97; *P* = 0.044). During finishing, it was lower in Long-term than Control steers (0.877 versus 1.11; *P* = 0.009) and tended to be lower than in Short-term steers (*P* = 0.059).

### Whole-community composition is associated primarily with the production stage, with no detectable overall treatment effect

To assess microbial responses across development, we analyzed 117 rumen metagenomes from 24 steers at five stages spanning 72 d of age through finishing. We profiled community composition and diversity, archaeal relative abundance, and genes associated with fermentation, methanogenesis, and alternative hydrogen sinks. Because an average of 24–54% of reads assigned to the community could not be resolved to species level (Fig. S2A), community-level comparisons used genus-level profiles. Stage, representing the combined effects of age and diet, explained 27% of genus-level compositional variation (PERMANOVA *P* < 0.001), whereas treatment explained 1% (*P* = 0.83), with no stage × treatment interaction (*P* = 0.71; Fig. S4A). OTU-level profiles, which do not depend on species assignment, gave the same result (treatment R² = 0.014, P = 0.78; interaction P = 0.95; Fig. S4D). Community composition (Fig. S2B,C) and diversity (Fig. S3) shifted across ration transitions, but neither differed detectably by treatment at any stage (Figs. S3 and S4B). Only two bacterial genera differed in abundance, both in Short-term steers at 240 d (Fig. S5). VFA profiles were not associated with whole-community composition at any stage (Fig. S4C).

### Sustained supplementation selectively affects rumen methanogens

Total archaeal relative abundance in Short-term steers was 60% lower than in Control steers at 72 d, while supplementation was ongoing (*q* = 0.038), but did not differ from Control at 100 d or any subsequent stage (Fig. 2A). In Long-term steers, archaeal relative abundance did not differ from Control at 72 d or during growing but was 64% lower on the step-up ration (*q* = 0.015) and 63% lower on the finishing ration (*q* = 0.020). Relative to Short-term steers, archaeal relative abundance in Long-term steers was 51% lower on the step-up ration (*q* = 0.090) and 60% lower on the finishing ration (*q* = 0.021).

**Figure 2.**
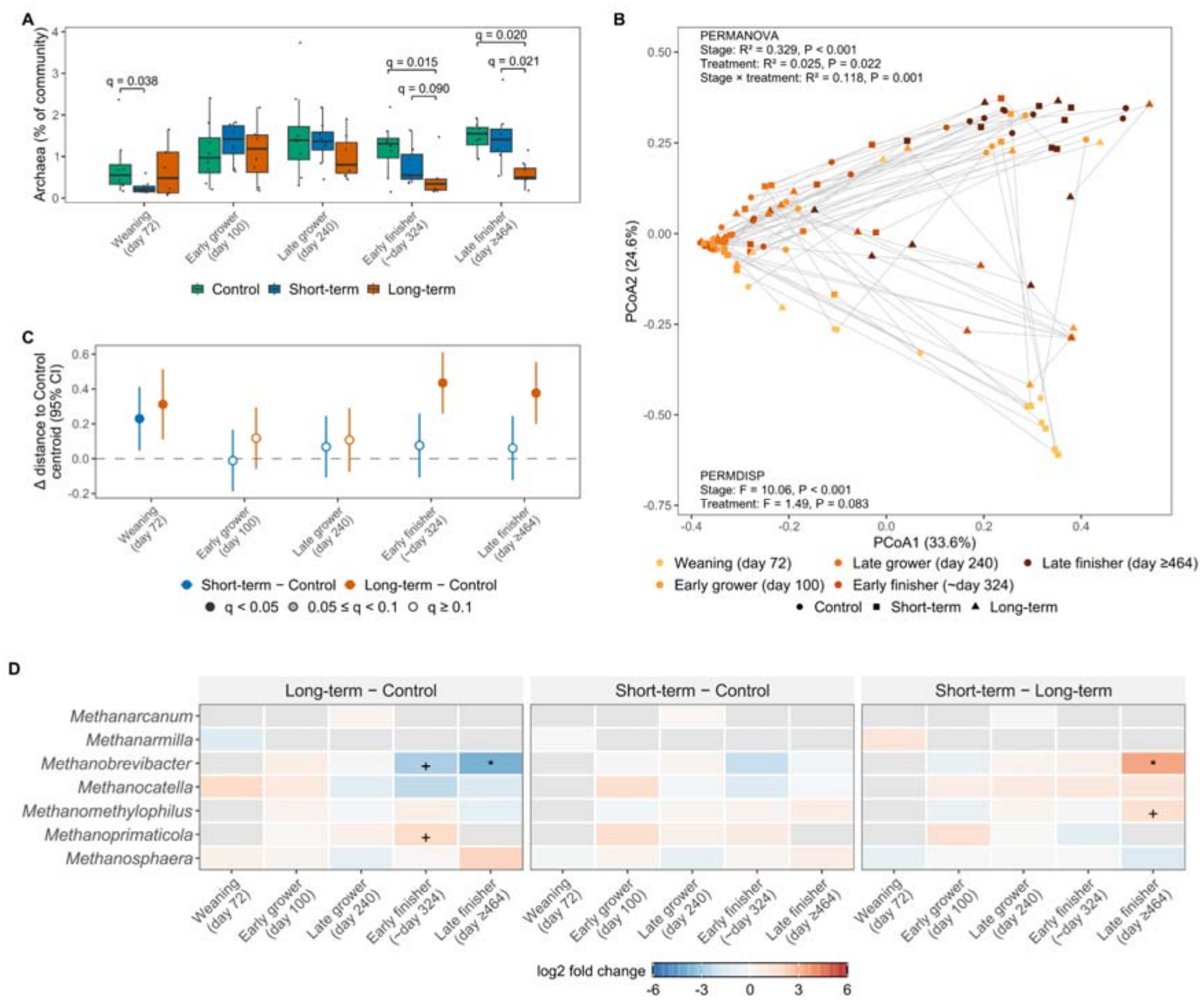
Bromoform lowers rumen archaea and shifts archaeal composition while it is supplied. **A)** Total archaea (% of the profiled community) in each steer by stage and treatment. Boxes show the median and interquartile range. Brackets show q values (*q* < 0.1) for treatment contrasts within each stage. **B)** PCoA of genus-level Bray–Curtis dissimilarities among archaea. Colour shows stage and shape shows treatment; grey lines join each steer’s samples in time order. PERMANOVA and PERMDISP results are shown in the panel. **C)** Difference in mean distance to the Control archaeal centroid between treated and Control steers at each stage; bars, 95% confidence intervals. Point fill: solid, *q* < 0.05; light, 0.05 ≤ *q* < 0.1; open, *q* ≥ 0.1. **D)** Log2 fold changes in abundance of archaeal genera (all genera tested) at each stage. *, *q* < 0.05; +, 0.05 ≤ *q* < 0.1. Stage is the combined effect of age and diet: weaning (72 d), early grower (100 d), late grower (240 d), early finisher (last sample on the step-up ration, 268–464 d) and late finisher (last sample on the finishing ration, 464–632 d).

Archaeal community composition was associated with stage (*R*² = 0.33), treatment (*R*² = 0.025, *P* = 0.022), and their interaction (*R*² = 0.118, *P* = 0.001; Fig. 2B). At 72 d, archaeal communities in both supplemented groups differed from Control (Short-term: +0.23, *q* = 0.015; Long-term: +0.31, *q* = 0.005; Fig. 2C). Short-term communities no longer differed detectably from Control after 100 d. Long-term communities also converged during growing but diverged on the step-up (+0.44) and finishing (+0.38) rations (both *q* < 0.001), partly reflecting greater among-steer dispersion. *Methanobrevibacter* contributed to this divergence (Fig. 2D) and was less abundant in Long-term than Control (*q* = 0.002) or Short-term steers (*q* = 0.005) during finishing. During step-up, *Methanobrevibacter* tended to decrease and *Methanoprimaticola* tended to increase (both *q* = 0.088). Archaeal composition was associated with VFA profiles at 72 d (*R*² = 0.38, *q* = 0.033; acetate alone, *q* = 0.007) and during step-up (*R*² = 0.34, *q* = 0.033), but not at other stages (Fig. S6).

### Methanogenesis markers decline without increased alternative hydrogen-sink gene abundance

Methanogenesis-associated gene abundance (percentage of community members carrying each gene; see Methods for details) generally paralleled archaeal responses (Fig. 3). The *mcrA* marker was lower in both supplemented groups at 72 d (*q* = 0.008), showed no treatment differences at 100 or 240 d, and was lower in Long-term steers during step-up (*q* = 0.010) and finishing (*q* = 0.021). At those later stages, Short-term steers had 4.5- and 5.2-fold greater *mcrA* abundance than Long-term steers (*q* = 0.036 and 0.021, respectively). Methanogen hydrogen-uptake hydrogenases showed similar patterns. Group 4h [NiFe] hydrogenase was lower in Short-term steers at 72 d (0.03-fold; *q* = 0.002); groups 3c and 4i and [Fe] hydrogenase showed trends (*q* = 0.077). Groups 3a, 3c, 4h, and 4i were lower in Long-term steers during step-up (q = 0.016–0.034). Group 1j [NiFe] uptake hydrogenase increased in Short-term steers at 72 d (2.5-fold; q = 0.007). No measured fermentation marker (q ≥ 0.10; Fig. S7) or alternative hydrogen/electron-sink marker associated with acetogenesis, fumarate, nitrate/nitrite, or sulfur metabolism differed by treatment at any stage. Thus, sustained supplementation coincided with reduced methanogenesis gene abundance, without detectable enrichment of the alternative-sink markers examined.

**Figure 3.**
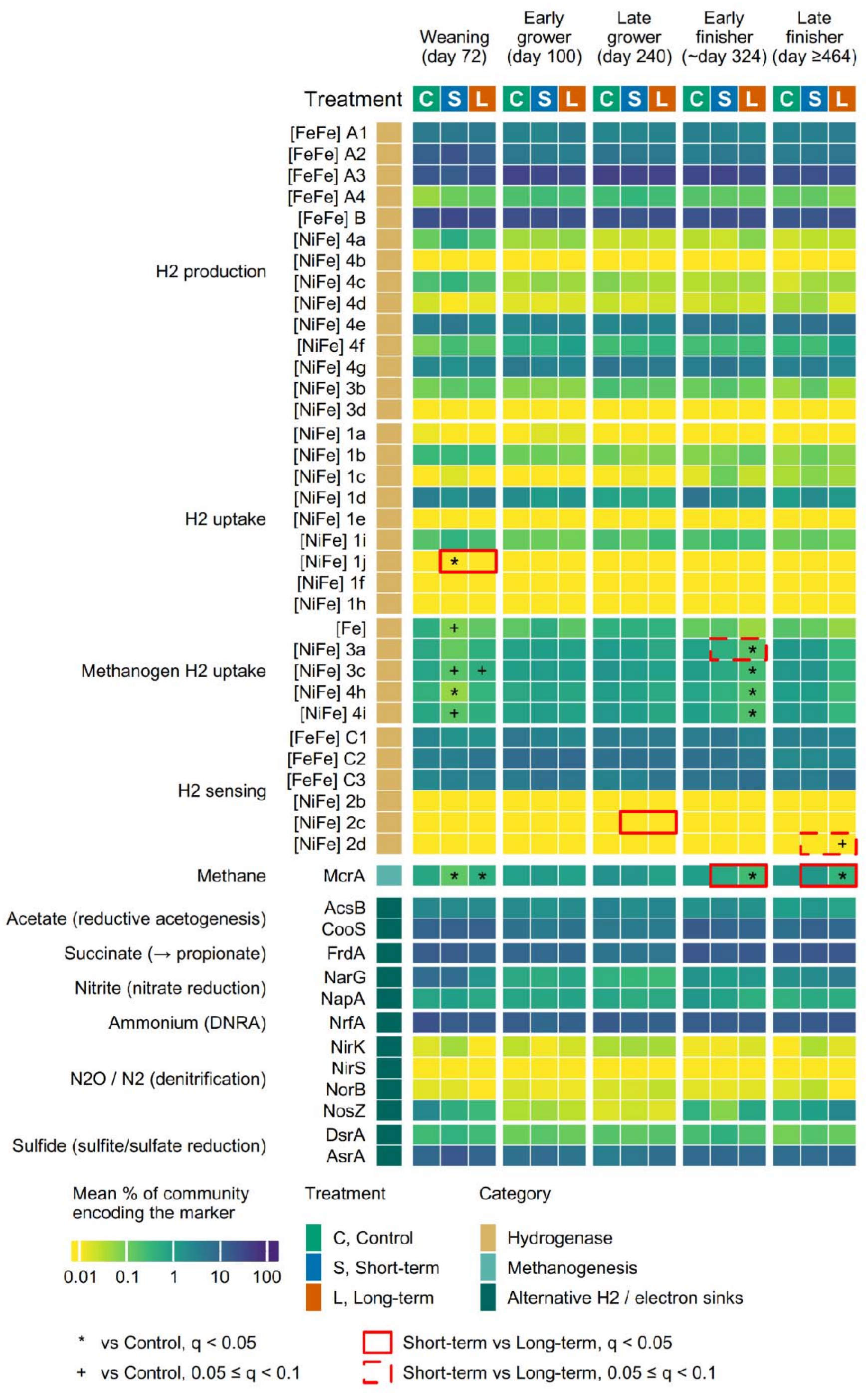
Methanogenesis and methanogen hydrogenase genes decline with bromoform, whereas alternative H_2_-sink genes do not change. Mean percentage of the community encoding each hydrogenase, methanogenesis (McrA) and alternative H_2_/electron-sink marker (marker RPKM relative to the mean RPKM of 14 single-copy ribosomal protein genes, ×100; shared log10 colour scale), by stage and treatment. Rows are grouped by category and by end product or role. Markers detected in fewer than 25% of samples in every treatment × stage group are not shown. Versus Control: *, *q* < 0.05; +, 0.05 ≤ *q* < 0.1. Boxes around the Short-term and Long-term cells mark Short-term versus Long-term contrasts (solid, *q* < 0.05; dashed, 0.05 ≤ *q* < 0.1).

## Discussion

### Sustained methane mitigation from early life through slaughter

The principal finding of this longitudinal study is that supplementation with a bromoform-containing seaweed oil was associated with substantial enteric methane mitigation from early life (i.e. postweaning) through slaughter.. Methane production in Long-term steers was reduced by 15.9% during growing and 65.7% during finishing compared with Control steers. During finishing, methane yield and intensity were reduced by 64.0% and 65.8%, respectively, demonstrating that the substantial reduction in methane production was not simply attributable to differences in feed intake or growth. Importantly, methane suppression was maintained during prolonged supplementation, with no evidence of a progressive decline in efficacy that would indicate adaptation compromising the methane mitigation response. These findings provide important evidence of the durability of methane inhibition with a seaweed-derived bromoform formulation across successive stages of cattle development and production.

The persistence of methane suppression through finishing is especially noteworthy given the potential for changes in rumen microbial communities during prolonged exposure to methanogenesis inhibitors. The rumen microbiome responds to changes in diet and environmental conditions (10), raising the possibility that prolonged methanogenesis inhibition could favor compensatory microbial responses that attenuate treatment efficacy (21). However, the present study found no evidence of declining methane mitigation during prolonged supplementation. Rather, substantial methane suppression was maintained through the final production stage. Although microbial communities undoubtedly continued to develop and respond to dietary transitions, these changes did not result in an observable loss of methane mitigation efficacy. This provides encouraging evidence that long-term supplementation with this formulation can maintain its effectiveness throughout an extended cattle production cycle.

### Dietary composition and bromoform dose influence methane mitigation

The substantially greater methane reduction observed during finishing likely reflects, at least in part, differences in dietary composition and bromoform concentration rather than supplementation duration alone. Previous research provides strong evidence that diet influences the efficacy of seaweed supplementation. In a 147-day study, Roque et al. (13) demonstrated a significant interaction between dietary forage concentration and methane mitigation, with reductions in methane yield increasing as dietary forage content decreased. At the higher seaweed inclusion rate, methane yield reductions increased from 51.9% with a high-forage diet to 80.0% with a low-forage finishing diet.

These findings are further supported by the meta-analysis of Kebreab et al. (22), which encompassed 14 studies and 39 treatment comparisons and demonstrated that the efficacy of bromoform-containing feed ingredients depends on both dose and dietary composition. Methane reductions increased with increasing bromoform dose and were greater in diets with higher starch concentrations, whereas higher neutral detergent fiber concentrations attenuated the response. Together, these studies provide complementary experimental and quantitative evidence that dietary composition is an important determinant of the methane mitigation response to bromoform-containing feed ingredients.

The interaction between diet and inhibitor dose has important implications for practical implementation. Dietary composition influences ruminal fermentation and metabolic hydrogen availability, with fiber- and starch-rich diets favoring different fermentation pathways that can affect methane formation (7, 22). Consequently, the response to a given concentration of bromoform may vary substantially among production systems and feeding stages. The findings of Roque et al. (13), the meta-analysis of Kebreab et al. (22), and the present study collectively suggest that optimizing supplementation according to dietary composition and production stage may be more effective than applying a uniform dose throughout the animal’s life. Nevertheless, the relative contributions of diet, dose, and supplementation duration cannot be separated in the present experimental design. Future studies that independently manipulate these factors would help establish their interactions and identify optimal supplementation strategies.

### Potential carryover effects of early-life supplementation

Although supplementation in Short-term steers ended at 85 d of age, CH_4_ production was 18.7% lower than in Control steers during finishing. However, CH_4_ yield showed only a tendency toward reduction, whereas CH_4_ intensity and H_2_ production did not differ between treatments. Furthermore, archaeal abundance and composition did not differ detectably from Control after supplementation withdrawal. These findings suggest a possible carryover effect on absolute CH_4_ production but provide limited evidence of persistent methanogenesis inhibition.

Previous research has demonstrated that interventions during early rumen development can influence methane emissions beyond the supplementation period, although the persistence of these effects has varied. Early life supplementation with 3-nitrooxypropanol reduced methane production by 11.6% after weaning and 17.5% at approximately one year of age (17), providing evidence that interventions during rumen development may produce lasting effects. The reduction in absolute CH_4_ production observed in Short-term steers during finishing was similar in magnitude to the late reduction reported in that study, although the present findings provide less consistent evidence across methane emission metrics. In contrast, methane production recovered relatively rapidly after withdrawal of chloroform and 9,10-anthraquinone, with suppression persisting for only approximately two weeks (18). Similarly, microbial differences induced by early life rumen inoculation were no longer detectable by six months of age (19). These contrasting findings suggest that the persistence of early life interventions depends on the inhibitor, timing and duration of exposure, microbial development, and subsequent dietary conditions.

The mechanisms underlying the lower absolute CH_4_ production observed during finishing in Short-term steers remain uncertain. Rumen microbial colonization during early development may influence subsequent community assembly and metabolic function, potentially creating opportunities for interventions to establish lasting changes in fermentation. However, the absence of detectable differences in archaeal abundance or broad archaeal community composition after supplementation withdrawal does not support persistent changes in the methanogenic community as an explanation for the lower absolute CH_4_ production. Changes in the activity of specific methanogenic populations, strain-level composition, interactions among microbial groups, or hydrogen generation and utilization could contribute to the observed response without being detected by the approaches used in the present study.

Unlike Long-term steers, Short-term steers did not exhibit a corresponding increase in emitted H_2_ during finishing. This difference suggests that the physiological mechanisms underlying lower methane emissions after withdrawal may differ from those operating during active bromoform supplementation. One possibility is that changes in fermentation altered the amount of hydrogen available for methanogenesis. Alternatively, changes in microbial metabolic activity or hydrogen utilization could have reduced methane production without generating a detectable increase in emitted hydrogen. However, DMI did not differ between Short-term and Control steers, and the measured fermentation responses did not establish a specific mechanism. Furthermore, GreenFeed measurements quantify emitted hydrogen rather than the complete ruminal hydrogen balance. These possibilities therefore remain hypotheses requiring further investigation.

The potential for persistent methane mitigation following early life supplementation has considerable practical significance. If confirmed, interventions applied during a relatively short period of rumen development could reduce methane emissions over a much longer portion of the production cycle, potentially decreasing the duration and cost of supplementation. The lower absolute CH_4_ production observed during finishing warrants further investigation, particularly because corresponding differences in methane yield, intensity, and H_2_ release were not detected. Future studies with larger animal populations, extended postwithdrawal monitoring, and detailed microbial functional analyses are needed to determine whether early life supplementation can reliably establish persistent methane mitigation and identify the mechanisms responsible.

### Feed intake, growth performance, and feed conversion efficiency

Sustained supplementation was associated with improved overall feed conversion efficiency, while no significant treatment difference in average daily gain was detected. Across the complete postweaning analysis period, Long-term steers had a 5.7% lower feed conversion ratio than Control steers, accompanied by a tendency toward lower DMI, while ADG did not differ significantly. These findings indicate that sustained supplementation was associated with improved feed utilization over the extended production period, with comparable growth achieved alongside a tendency toward reduced feed intake.

Treatment differences in DMI, ADG, and FCR were not consistently detected within the individual Grower or Finisher phases. However, the overall analysis integrated performance across the extended postweaning period and identified an improvement in FCR associated with sustained supplementation. This distinction highlights the importance of evaluating productive responses over sufficiently long periods, because relatively modest differences in feed intake and growth may accumulate across successive production stages without being detected in individual phase comparisons.

The improvement in FCR is consistent with findings from some previous studies of bromoform-containing feed ingredients. Roque et al. (13) reported lower DMI and improved feed conversion efficiency at higher *Asparagopsis* inclusion rates, whereas other studies demonstrated substantial methane suppression without clear improvements in growth or feed efficiency (12–15, 23). These differences suggest that productive responses to bromoform-containing additives may depend on dietary composition, inhibitor concentration, duration of exposure, and animal physiological stage. The present findings extend this evidence by demonstrating an improvement in feed conversion over a prolonged supplementation period, without a detectable reduction in ADG.

The reduction in FCR should not necessarily be attributed directly to improved recovery of energy otherwise lost as methane. Although methane represents an energetic loss to the animal, inhibition of methanogenesis does not guarantee that all spared reducing equivalents will be redirected toward productive metabolic pathways (24). In the present study, H_2_ emissions increased substantially, while propionate concentrations did not increase, indicating that the fate of the spared hydrogen was complex. Moreover, digestibility, retained energy, heat production, and the complete hydrogen balance were not quantified. The mechanisms underlying the improvement in FCR therefore remain unresolved. Nevertheless, the combination of sustained methane suppression, unchanged ADG, and improved overall feed conversion provides encouraging evidence that prolonged supplementation can reduce methane emissions without compromising animal productivity.

### Hydrogen release and rumen fermentation

The reduction in methanogenesis in Long-term steers was accompanied by increased H_2_ emissions during both growing and finishing, with a substantially greater response during finishing. Methanogens provide a major pathway for disposal of reducing equivalents generated during ruminal fermentation (6–8). Increased H_2_ emissions have also been reported following methane inhibition by *Asparagopsis*, other bromoform-containing products, and alternative methanogenesis inhibitors in cattle (12–14, 18, 23). The opposing CH_4_ and H_2_ responses observed in the present study are therefore consistent with sustained inhibition of methanogenesis and incomplete utilization of the spared hydrogen through alternative metabolic pathways.

The magnitude of the H_2_ response during finishing was particularly pronounced, with emissions increasing by 469% in Long-term steers. This response provides additional physiological evidence that methanogenesis remained strongly inhibited during prolonged supplementation. However, emitted H_2_ represents only one possible destination for hydrogen that would otherwise have been incorporated into methane. Other potential sinks include dissolved H_2_, formate, microbial biomass, reduced fermentation products, reductive acetogenesis, and alternative electron-accepting reactions. A meta-analysis of methanogenesis-inhibited rumen fermentation demonstrated that recovery of hydrogen in measured CH_4_, H_2_, propionate, and butyrate was generally incomplete, with the extent of recovery depending on substrate, inhibitor, and fermentation conditions (24). Consequently, the increased H_2_ emissions observed here should not be interpreted as a complete accounting of the hydrogen spared from methanogenesis.

The VFA results indicate that sustained supplementation influenced ruminal fermentation, although the responses did not demonstrate substantial redirection of reducing equivalents toward propionate formation. During finishing, Long-term steers had lower acetate concentrations and a lower acetate:propionate ratio, whereas propionate concentrations remained unchanged. Branched-chain VFA concentrations were greater in the same animals. Total VFA concentration was not significantly affected by treatment, although it tended to be lower in Long-term than Control steers during finishing. These findings indicate changes in the concentrations of specific fermentation products but do not establish corresponding changes in their rates of production.

Interpretation of VFA concentrations requires caution because measurements at discrete sampling times reflect the combined effects of production, absorption, interconversion, passage, rumen liquid volume, and sampling time. Although rumen fluid sampling was standardized across treatments and precautions were taken to minimize saliva contamination, some dilution during oral stomach tubing cannot be excluded, particularly because rumen pH was not measured. Previous studies have similarly reported variable fermentation responses following inhibition of methanogenesis, including lower acetate:propionate ratios without proportional increases in propionate and changes in butyrate or minor fermentation products (18, 23–25). In the present study, the lower acetate concentration, unchanged propionate concentration, and substantial increase in emitted H_2_ suggest that the measured fermentation pathways did not fully compensate for the inhibition of methanogenesis. However, the complete distribution of spared reducing equivalents among alternative pathways remains unresolved. Reverse β-oxidation may also contribute to the formation of longer-chain fatty acids, including valerate and hexanoate, as demonstrated in rumen-derived microbial cultures and described in gut microbial communities (30, 31). However, hexanoate was not measured in the present study, and valerate concentrations did not differ among treatments, limiting conclusions about the contribution of this pathway.

Understanding the fate of hydrogen following sustained inhibition of methanogenesis is important for evaluating the broader metabolic consequences of methane mitigation. Although methane reduction provides a direct environmental benefit, the extent to which spared reducing equivalents can be redirected toward energetically useful fermentation products may influence animal performance. Future studies integrating measurements of dissolved hydrogen, hydrogen partial pressure, fermentation fluxes, microbial activity, and whole-animal energy balance would help clarify these relationships.

### Sustained supplementation alters rumen methanogen abundance and composition

The metagenomic findings provide important mechanistic insight into the sustained methane mitigation response. Although overall rumen microbial community composition was primarily associated with the production stage, reflecting concurrent changes in animal age and diet, supplementation produced more targeted effects on methanogenic archaea. In Long-term steers, archaeal abundance did not differ significantly from Control at 72 d or during growing but was 64% lower during step-up and 63% lower during finishing. These reductions coincided with the production stages in which methane mitigation was most pronounced, providing evidence that sustained supplementation influenced the methanogenic community during later development.

The microbial response was not uniform across methanogenic taxa. *Methanobrevibacter*, a major hydrogenotrophic methanogen, was particularly affected, whereas *Methanoprimaticola*, a methyl-reducing methanogen within the Methanomassiliicoccales, tended to increase during step-up. Similar differential responses have been observed with other methanogenesis inhibitors. In calves supplemented with 3-nitrooxypropanol, *Methanobrevibacter* declined substantially, by approximately 15-fold at the higher dose, whereas *Methanomethylophilus*, another methyl-reducing methanogen, was less affected (9). Lawther et al. (26) also reported depletion of *Methanobrevibacter* and *Methanosphaera*, together with enrichment of *Candidatus Methanomethylophilus*, in dairy cows supplemented with *Asparagopsis*.

These findings suggest that methane inhibition can alter the relative abundance of different methanogenic groups rather than uniformly suppressing all archaea. Differences in substrate utilization, hydrogen requirements, and ecological interactions may contribute to these responses. Methyl-reducing methanogens use methylated compounds as electron acceptors and require less H_2_ per molecule of methane produced than hydrogenotrophic methanogens reducing CO_2_. These differences may allow methyl-reducing methanogens to remain competitive at low H_2_ partial pressures, provided that suitable methylated substrates are available (27). Such metabolic differences could potentially influence their responses to altered hydrogen availability or inhibition of methanogenesis. However, the observed changes in relative abundance do not establish differences in inhibitor susceptibility or demonstrate that methyl-reducing methanogens compensated functionally for the reduction in hydrogenotrophic methanogenesis.

The reduction in archaeal abundance was accompanied by substantially lower abundance of the methyl-coenzyme M reductase gene (*mcrA*), a functional marker associated with methane formation. At stages when archaeal abundance was significantly reduced, *mcrA* abundance was approximately 82 to 85% lower. This contrasts with findings reported by Lawther et al. (26), who observed changes in methanogenic community composition without a corresponding reduction in *mcrA*. The decrease in *mcrA* in the present study provides additional molecular evidence consistent with suppression of the methanogenic community during sustained supplementation. However, gene abundance reflects genetic potential rather than direct enzyme activity or methane production rates.

Despite the pronounced increase in H_2_ emissions during finishing, there was no detectable enrichment of the measured genes associated with alternative hydrogen-utilizing pathways, including reductive acetogenesis, fumarate reduction, nitrate and nitrite reduction, sulfite reduction, or the fermentation pathways examined. This contrasts with observations in calves supplemented with 3-nitrooxypropanol, where a 9- to 12-fold increase in H_2_ emissions was accompanied by greater abundance of acetogenesis-associated genes and increased expression of Wood–Ljungdahl pathway transcripts (9). Differences between studies may reflect the inhibitor, animal age, diet, duration of exposure, or microbial community composition.

The absence of detectable increases in alternative hydrogen-utilization genes does not necessarily indicate that these pathways were metabolically inactive or unresponsive. The present analysis quantified DNA rather than RNA transcripts or metabolic fluxes, and changes in pathway activity could occur without corresponding increases in gene abundance. Furthermore, with only seven to eight steers per treatment, statistical power to detect relatively small or transient microbial responses was limited. More detailed longitudinal analyses, including metatranscriptomics and measurements of microbial metabolic activity, would help determine whether alternative hydrogen-utilizing pathways respond to prolonged inhibition of methanogenesis.

The early life treatment also produced important microbial observations. Archaeal abundance in Short-term steers was 60% lower than Control at 72 d, while supplementation was ongoing, but no significant differences were detected after withdrawal. Similarly, archaeal community composition no longer differed detectably from Control after 100 d. Nevertheless, Short-term steers had lower absolute CH_4_ production during finishing, despite the absence of detectable differences in archaeal abundance or composition after supplementation withdrawal. This finding raises the possibility of residual effects not captured by the present taxonomic analyses, although it does not establish persistent methanogenesis inhibition.

A relatively stable microbial community at the genus or broader taxonomic level does not exclude changes in functional activity, species or strain composition, or interactions among microorganisms. Functional responses may occur without major changes in overall taxonomic diversity (28), and previous studies have demonstrated that methane inhibition can influence microbial community structure, hydrogen metabolism, and ruminal fermentation without producing uniform responses across all microbial groups (29). Strain-resolved metagenomics and metatranscriptomics could help determine whether specific methanogenic populations or metabolic pathways retain functional differences following early life supplementation, even when broad archaeal abundance and composition appear similar to those of unsupplemented animals.

The potential role of microbial community assembly during early rumen development also warrants further investigation. Early life inhibition of methanogenesis could influence microbial interactions during a period when the rumen ecosystem is still developing. Ecological priority effects, in which early colonization influences the subsequent establishment of microbial populations, offer one possible explanation for lasting responses. However, the present study did not directly test this mechanism. Future experiments could evaluate whether combining early life methanogenesis inhibition with interventions favoring alternative hydrogen-utilizing microorganisms enhances the persistence of methane mitigation following withdrawal. Such approaches could provide new opportunities for reducing lifetime methane emissions without requiring continuous supplementation.

### Implications for sustainable cattle production and future research

The findings of this study have important implications for the development and implementation of methane mitigation strategies in cattle production. First, the sustained reduction in methane emissions through finishing demonstrates that prolonged supplementation with a seaweed-derived bromoform formulation can maintain substantial efficacy over an extended production period. The absence of evidence for declining mitigation efficacy during prolonged supplementation addresses an important concern regarding the durability of methanogenesis inhibition. Second, the improvement in overall FCR without a detectable reduction in ADG suggests that sustained supplementation can achieve environmental benefits without compromising productive performance under the conditions evaluated.

Third, the stronger methane mitigation response during finishing highlights the importance of dietary composition and inhibitor dose. Together with previous experimental findings and meta-analytical evidence, the present results suggest that supplementation strategies may benefit from optimization according to production stage and ration composition. This may have implications for both the biological efficacy and economic efficiency of methane mitigation programs.

Fourth, the lower absolute CH_4_ production observed in Short-term steers during finishing suggests a possible carryover effect of early-life supplementation. However, the absence of significant differences in methane yield and intensity limits the evidence for persistent methane mitigation. Although confirmation in larger studies is necessary, this finding raises the possibility of reducing methane emissions beyond the period of active supplementation. Such an approach could have substantial practical value if persistent reductions can be reliably achieved.

Several limitations should be considered when interpreting these findings. The experiment included eight steers per treatment at allocation, with one Short-term steer euthanized before finishing, limiting statistical power for some comparisons. Changes in diet, inhibitor concentration, animal age, and duration of exposure occurred concurrently, preventing their independent contributions to methane mitigation from being established. Although the longitudinal measurements provide evidence of sustained efficacy, the study was not designed to isolate the mechanisms responsible for the stronger finishing response or the apparent persistence of lower methane emissions after early life supplementation.

Practical implementation will also require consideration of product safety, residues in edible tissues, long-term animal health, cost, and the consistency of responses across cattle populations and production systems. The environmental implications should be evaluated using comprehensive life cycle assessment, accounting for feed production, additive manufacture, animal productivity, and other relevant sources of emissions. Importantly, future experiments should independently evaluate the effects of diet, dose, and supplementation duration while quantifying cumulative methane reductions over the complete production period. Larger studies specifically designed to test the persistence of early life interventions would be particularly valuable.

Although bromoform concentrations were analytically verified in each oil batch before shipment and used to formulate the supplemented diets, concentrations in the mixed rations were not independently measured. Therefore, potential variation in bromoform concentration during storage, mixing, and feed delivery cannot be excluded.

## Conclusion

This longitudinal study demonstrates that supplementation with a bromoform-containing seaweed oil can sustain substantial enteric methane mitigation from early life (i.e. postweaning) through slaughter, with no evidence of declining efficacy during prolonged supplementation. Methane production was reduced by 15.9% during growing and 65.7% during finishing, with the greater finishing response likely influenced by dietary composition and inhibitor dose. Sustained supplementation also improved overall feed conversion ratio by 5.7% without a detectable reduction in average daily gain. Supplementation restricted to early life was associated with 18.7% lower absolute CH_4_ production during finishing, but did not significantly affect methane yield or intensity, providing limited evidence for persistent methane mitigation after withdrawal. Microbial analyses demonstrated targeted reductions in methanogenic archaea during sustained supplementation, while changes in hydrogen emissions and fermentation profiles indicated that the metabolic consequences of methanogenesis inhibition remain incompletely understood. Collectively, these findings provide evidence for the long-term efficacy of seaweed-derived bromoform supplementation and identify promising opportunities for optimizing methane mitigation through dietary management and early life interventions.

## Materials and Methods

### Animals, treatments, and experimental design

The study followed a blocked longitudinal design with repeated measurements, comprising three treatments and eight blocks. Twenty-four Holstein steer calves born over approximately 300 d were assigned to treatments in rotation by birth order, with each sequence of three consecutive births forming a block. Treatments were Control (*n* = 8), without bromoform; Short-term (*n* = 8), supplemented from 1 to 4 d of age through 85 d; and Long-term (*n* = 8), supplemented from 66 d of age until slaughter. All procedures were approved by the University of California, Davis Institutional Animal Care and Use Committee (Protocol No. 23790).

Bromoform was supplied as Brominata Oil (Blue Ocean Barns, Kailua-Kona, HI, USA), a bromoform-containing seaweed oil incorporated into the calf starter or total mixed ration (TMR). The bromoform concentration of each oil batch was analytically determined by Blue Ocean Barns before shipment, and the certified batch-specific concentration was used to calculate the amount of oil added to the diets. Upon receipt, the oil was stored in its original containers in the laboratory. Portions were transferred to amber glass bottles wrapped with opaque tape and transported to the animal facilities as needed, generally daily, to minimize exposure to light and uncontrolled environmental conditions. Diets were initially formulated to supply 16 mg bromoform/kg DM and subsequently 35 mg/kg DM; the change was implemented through a 9-d ramp-up on the same calendar dates for all supplemented steers. Bromoform concentrations in the mixed rations were not independently verified. Among Short-term steers, five received only 16 mg/kg DM, two entered the transition at 8 and 71 d of age, and one received only 35 mg/kg DM. Among Long-term steers, six entered the transition between 71 and 204 d of age, and two received only 35 mg/kg DM. Calves were weaned at 59 d of age. Steers were slaughtered at 480 to 669 d of age, except for one Short-term steer euthanized because of pneumonia at 277 d.

### Diets and management

Calves received calf starter from the first days of life and a growing TMR from 49 d of age, followed by starter and transition step-up rations and a finishing TMR. Steers entered the finishing phase in three shipments at median ages of 333, 349, and 438 d. The growing, starter, transition, and finishing rations were fed for median durations of 37.3, 4.6, 2.0, and 27.7 wk, respectively.Feed was offered ad libitum, and individual intake was determined from feed offered and refusals during individual housing or recorded using the SmartFeed Pro system (C-Lock Inc., Rapid City, SD, USA) during group housing. The same basal TMR was used across treatments within each feeding phase. For supplemented steers, Brominata Oil was weighed using a benchtop balance, dispensed onto the TMR with disposable serological pipettes, and mixed for 3 min using a cement mixer immediately before feeding. Oil inclusion rates were calculated using the certified batch-specific bromoform concentrations. The prepared TMR was delivered directly to the feeding troughs, and weighed feed refusals were discarded. Diet ingredients and nutrient composition are reported in Tables S1 and S2.

### Measurements and sampling

Methane, CO_2_, and H_2_ emissions were measured using two GreenFeed units. All steers began using the GreenFeed system at 66 d of age, although the first valid emission measurements were obtained between 66 and 90 d of age, depending on the animal. Both GreenFeed units underwent weekly calibrations using manufacturer-certified standard gases and monthly CO_2_ recovery tests. Air filters were maintained weekly. During the analysis period, 9,811 visits were recorded, corresponding to a median of 0.9 visits per steer per day. Each visit provided a mean of 4.6 min of accepted gas data (range, 2.0 to 18.6 min). DMI was recorded daily, BW was recorded every 7 d, and rumen fluid was collected every 28 d for VFA analysis.

Ruminal fluid was collected using the oral stomach-tubing procedure described previously (30). Ruminal fluid was obtained using a rumen fluid extractor (Drench-Mate®, B & B Manufacturing, Sumas, WA, USA) connected to a vacuum pump (Medela AG, Baar, Switzerland). To ensure sampling from the central ruminal region, age-specific collection devices were used. For calves younger than 3 months of age, an extractor with a diameter of 1.2 cm and length of 5.8 cm connected to tubing with a diameter of 1.0 cm and length of 170 cm was inserted approximately 100–125 cm. For older animals, a larger extractor (1.9-cm diameter and 8-cm length) attached to a 200-cm outer tube (1.5-cm diameter) was inserted approximately 150–170 cm. Rumen fluid samples were collected between 7:00 and 8:00 a.m., before the morning feeding, following the same procedure across all animals and treatments. A clean rumen fluid extractor (RFE) was used exclusively for each animal at each sampling event, without reuse between animals. The RFE was designed to minimize saliva contamination, and the initial portion of rumen fluid collected was discarded before obtaining the sample used for analysis. Rumen pH was not measured. Immediately following collection, samples were aliquoted into sterile cryovials, snap-frozen in liquid nitrogen, and stored at −80°C until analysis.

Ruminal fluid was subsequently used for volatile fatty acid (VFA) quantification and microbial community profiling. For VFA analysis, 2 mL of ruminal fluid was centrifuged at 13,000 × g for 10 min at 4°C. Subsequently, 20 μL of 85% metaphosphoric acid was added to 1 mL of supernatant, and samples were incubated overnight at 4°C. Following a second centrifugation (13,000 × g for 10 min at 4°C), samples were filtered through 0.22-μm polyethersulfone (PES) filters. Filtered extracts (1 μL) were analyzed using a 7820A gas chromatograph (Agilent Technologies, Santa Clara, CA, USA) equipped with a flame ionization detector (FID) and a 30 m × 0.25 mm FFAP capillary column (0.25 μm film thickness). Helium was used as the carrier gas at a constant pressure of 57 kPa. Samples were injected in split mode (10:1) with an injector temperature of 250°C. The oven temperature program consisted of an initial temperature of 60°C held for 2 min, followed by an increase to 180°C at a rate of 10°C min−1. Concentrations of acetate, propionate, isobutyrate, butyrate, isovalerate, and valerate were quantified using external calibration curves prepared from eight standard solutions ranging from 2.5 to 150 mM. All samples were analyzed in duplicate.

Total VFA concentration was calculated as the sum of individual VFAs. The acetate:propionate ratio was calculated from molar concentrations of acetate and propionate. Rumen fluid samples were collected from 72 d (weaning; calf starter plus grower TMR), 100 d (early grower), 240 d (late grower), the steer’s last collection on the step-up ration (early finisher; 268 to 464 d, median 324 d) and its last collection on the finishing ration (late finisher; 464 to 632 d). This gave 117 samples from 24 steers. One Long-term steer was not sampled at 240 d, and the Short-term steer euthanized before finishing contributed no finisher samples. DNA was extracted from 400 µL of rumen fluid mixed 1:1 with DNA/RNA Shield (Zymo Research), using the ZymoBIOMICS MagBead DNA/RNA Kit (Zymo Research) according to the manufacturer’s protocol. DNA was quantified by Qubit fluorometry (Thermo Fisher Scientific) and stored at −80 °C until library preparation. Library preparation and sequencing were performed by Novogene Corporation on an Illumina NovaSeq X Plus (2 × 150 bp), targeting 30 Gb of raw sequence per sample. After quality control, host reads were removed by mapping read pairs to the Bos taurus genome ARS-UCD2.0 (GenBank GCA_002263795.4) using Bowtie 2 version 2.5.4 with default settings (31). Only pairs that did not align concordantly to the host genome were kept for downstream analyses. Taxonomic profiles were generated directly from reads using SingleM version 0.21.3 with GTDB release 232 (32).

Functional potential for hydrogen metabolism and fermentation was profiled directly from reads using previously described screening approaches and thresholds (33, 34). Host-depleted reads were searched using DIAMOND blastx (35) against HydDB (36) and a curated metabolic-marker collection (37). Only the top-scoring match for each read was retained. Matches shorter than 40 amino acids were discarded, as were matches below 50% amino-acid identity (60% for [FeFe] and group 4 [NiFe] hydrogenases). Marker counts were converted to RPKM using the average length of each marker’s reference proteins and the sample’s total read count. They were then scaled to the mean RPKM of the 14 single-copy ribosomal protein genes used by SingleM, so that 100 × this ratio approximates the percentage of community members carrying the gene. Only markers present in at least 25% of samples in one or more treatment × stage groups were kept.

### Data processing

The analysis period began at 86 d of age, the day after Short-term supplementation ended, through the last day with recorded TMR intake for each steer, which occurred a median of 2 d (range, 2 to 4 d) before slaughter or euthanasia. Long-term steers had received bromoform for 20 or 21 d when the analysis period began; this interval was considered adaptation to supplementation.

GreenFeed CH_4_ and CO_2_ visits were screened on the log scale within steer and ration group (growing, step-up, and finishing rations) using a centered moving median of 21 visits. A visit was excluded when it differed by more than three robust SD, calculated as 1.4826 times the median absolute deviation (38). A ration group with fewer than 11 visits was screened together with the subsequent group. The procedure excluded 3.0%, 2.8%, and 3.0% of CH_4_ visits and 1.7%, 1.8%, and 2.0% of CO_2_ visits for Control, Short-term, and Long-term steers, respectively. H_2_ visits were not screened because the same rule flagged 7.2% of Long-term observations compared with 0.8% in each other treatment and would have removed part of the treatment response. Retained visits were averaged by steer and day. Daily DMI was screened using the same rule over a centered moving median of 21 d.

Individual VFA were expressed as concentrations (mmol/L). An acid not detected in a sample was assigned a concentration of zero. Isobutyrate and isovalerate were summed and reported as branched-chain VFA. Total VFA concentration was calculated as the sum of acetate, propionate, isobutyrate, butyrate, isovalerate, and valerate. The acetate:propionate ratio was calculated within each sample from the corresponding molar concentrations. Each variable was then averaged across the samples available for each steer and analysis period. The acetate:propionate outcome therefore represents the mean of the sample-specific ratios rather than the ratio of the mean acetate and propionate concentrations. VFA observations were not screened for outliers because each sample could be compared with only two to four neighboring samples from the same steer. Body weights were screened using the GreenFeed rule over a centered moving median of five measurements. Each weighing was evaluated using two measurements on either side, and ration groups with fewer than five weighings were combined with the subsequent group. A penalized piecewise-linear P-spline with weekly knots and a second-order difference penalty was fitted for each steer (39). The smoothing penalty was selected by generalized cross-validation using an inflation factor of 1.4 (40). The final weighing of 18 steers, obtained after feed withdrawal for slaughter, was excluded. ADG was derived from the fitted BW trajectory.

### Statistical analysis

Responses were analyzed in R version 4.5.3 using marginal models fitted by REML with mmrm version 0.3.19 (41, 42). The steer was the experimental unit. Three models were fitted. The phase model was the primary repeated-measures analysis and included up to two measurements per steer, Grower and Finisher (43, 44). The monthly repeated-measures model used one value per month counted from 86 d of age to describe response trajectories. The single-value model compared FCR, DMI, and ADG using one value per steer and was fitted separately to the complete analysis period and the last 4 months before slaughter. Starter and transition rations were treated as adaptation to the finishing diet rather than as separate phases, but their days contributed to the monthly and single-value models.

For each steer, responses were calculated over the days within each phase, month, complete analysis period, and final 4-month period. Daily CH_4_, CO_2_, H_2_, and DMI values and VFA samples were averaged over the relevant days. ADG was calculated as the change in the fitted BW curve divided by the number of days; a final month shorter than 7 d was not assigned an ADG. CH_4_ yield, CH_4_ intensity, and FCR were calculated as ratios over the same days. The Short-term steer euthanized before the finishing ration was excluded from the single-value models.

The phase model included treatment, phase, block, treatment × phase, and block × phase as fixed effects, with mean steer age centered within phase as a covariate. The block × phase interaction was included because animals within each block were born during the same period and consequently passed through the production phases on approximately the same calendar dates. Because 16 steers were already in the Grower phase when supplemented feeds reached 35 mg bromoform/kg DM, a sensitivity analysis restricted Grower observations to days after that date. The single-value model included treatment and block. The monthly model included treatment, month, their interaction, and block, with the proportions of days on step-up and finishing rations centered within month as covariates. A month entered the monthly model only when at least three steers from each treatment had data; consequently, observations from 573 d of age onward were excluded from the monthly analysis.

For the phase model, candidate within-steer covariance structures were compound symmetry with equal variances and unstructured covariance with different variances. For the monthly model, candidates were compound symmetry, first-order autoregressive, and Toeplitz structures, each with equal or heterogeneous variances across months. Each structure could be common to all treatments or estimated separately by treatment. For the single-value model, candidates included a common residual variance and treatment-specific residual variances. Structures were compared using AIC from REML fits (45, 46). Among structures within two AIC units of the minimum, the model with fewer parameters was retained. Standard errors and denominator degrees of freedom used the Kenward-Roger approximation (47). Normalized residuals were evaluated using Shapiro-Wilk tests, Q-Q plots, and residual-versus-fitted plots. H_2_ production was analyzed on the log scale in the monthly model because residual variance differed among treatments and residuals departed from normality on the original scale; least squares means were back-transformed.

Least squares means were obtained with emmeans version 2.0.0 and compared using Tukey adjustment within phase, month, and each single-value model (48). Percentage changes relative to Control and Tukey-adjusted 95% confidence intervals for ratios were calculated from least squares means using Fieller’s theorem (49). Effects were considered significant at P ≤ 0.05 and tendencies at 0.05 < P ≤ 0.10.

Total archaea abundance, alpha diversity and each functional marker were compared among treatments within each stage (Long-term vs. Control, Short-term vs. Control and Short-term vs. Long-term) in linear mixed models with stage, treatment nested in stage and a random steer intercept. Alpha diversity (Shannon, richness and Pielou evenness) was calculated at OTU level for each of the 14 marker genes after rarefying it to its minimum depth across samples (10 iterations), averaged over iterations and markers, and analyzed with the same model. P values were adjusted using the Benjamini–Hochberg procedure (50) within stage, and for functional markers within stage and functional category.

Beta diversity was assessed using Bray–Curtis dissimilarities of genus-level profiles, visualized by principal coordinates analysis, and tested by PERMANOVA (51) using the adonis2 function in the vegan package (52). Stage was tested by permuting samples within steer (9,999 permutations), and treatment and the interaction by permuting treatment among steers (999 permutations). Dispersion was tested with PERMDISP. To test whether treated steers converged on Control, the distance of each sample to its stage’s Control centroid in PCoA space was analyzed with the mixed model above, with BH adjustment within the stage. Associations between community composition and rumen VFA were tested at each stage by db-RDA of genus Bray–Curtis on standardized acetate, propionate and butyrate (mol/100 mol) and total VFA (9,999 permutations). The overall tests were BH-adjusted across the five stages, and single-VFA db-RDAs within the stage. Differential abundance of genera was tested with MaAsLin 3 (53) at each stage. Features present in at least 50% of the steers of one group were tested. P values were BH-adjusted within stage, contrast and model, separately for archaea and bacteria. All analyses were run in R 4.5.1 with the steer as the experimental unit. Differences were considered significant at q ≤ 0.05 and tendencies at 0.05 < q ≤ 0.10.

## Acknowledgments

We thank Maria Patino and the staff of the UC Davis Dairy Facility; Selby Boerman and the staff of the UC Davis Feedlot Facility; and Kristy Portillo, Mark Rubio, and the UC Davis animal facilities staff for their assistance. We also thank the 23 undergraduate interns who contributed to animal monitoring, sample collection, and routine experimental activities. This work was supported in part by Lyda Hill Philanthropies, Acton Family Giving, the Valhalla Foundation, Hastings/Quillin Fund - an advised fund of the Silicon Valley Community Foundation, the CH Foundation, Laura and Gary Lauder and Family, the Sea Grape Foundation, the Emerson Collective, Mike Schroepfer and Erin Hoffman Family Fund - an advised fund of Silicon Valley Community Foundation, the Anne Wojcicki Foundation through The Audacious Project at the Innovative Genomics Institute.

## Author Contributions

P.M.-F., R.S., M.H., and E.K. designed research; P.M.-F. performed research; M.Y. performed microbiome analyses; P.M.-F., M.Y., and J.F.R.-A. analyzed data; P.M.-F., M.Y., and E.K. wrote the paper; S.W. performed VFA analysis; and all authors reviewed and approved the manuscript.

## Competing Interest Statement

P.M.-F., M.Y., J.F.R.-A., R.S., S.W., and M.H. declare no competing interests. E.K. formerly served as a scientific advisor to Blue Ocean Barns.

## Notes

### Competing Interest Statement

The authors have declared no competing interest.

