## Supplementary Information for "Long-Term Seaweed Supplementation Sustains Methane Mitigation in Cattle"

*Corresponding author: Ermias Kebreab, Rohan Sachdeva. Email: [ekebreab@ucdavis.edu](mailto:ekebreab@ucdavis.edu), [rohansach@berkeley.edu](mailto:rohansach@berkeley.edu)

This PDF file includes Tables S1 and S2 and Figures S1–S7.

**Table S1.** Ingredient composition of experimental diets (% of diet dry matter).

| Ingredient | Grower TMR | Starter TMR | Transition TMR | Finisher TMR |
| --- | --- | --- | --- | --- |
| Rolled corn | 18.00 | 41.99 | 51.12 | 52.34 |
| DDGS | 6.00 | 20.00 | 20.00 | 26.88 |
| Added fat | 1.00 | 1.50 | 2.00 | 2.75 |
| Molasses | 8.00 | 8.00 | 7.00 | 0.87 |
| Water | 5.50 | – | – | – |
| Alfalfa hay | 30.00 | 15.00 | 10.00 | – |
| Wheat hay | 30.00 | 12.00 | 8.00 | 10.33 |
| Calcium carbonate | 0.82 | 0.82 | 1.15 | 1.45 |
| Urea | 0.35 | 0.35 | 0.40 | – |
| Beef trace mineral salt | 0.31 | 0.32 | 0.32 | – |
| Salt | – | – | – | 0.30 |
| Magnesium oxide | – | – | – | 0.03 |
| UMW Feedlot Premix | – | – | – | 0.04 |

DDGS, dried distillers grains with solubles; TMR, total mixed ration. A dash indicates that the ingredient was not included in the diet.

**Table S2.** Analyzed nutrient composition of calf starter and experimental total mixed rations.

| Variable | Calf Starter | TMR | | | |
| --- | --- | --- | --- | --- | --- |
|  |  | Grower | Starter | Transition | Finisher |
| DM (%) | 86.2 | 83.2 | 85.2 | 84.7 | 83.3 |
| CP (%) | 20.2 | 15.3 | 15.7 | 15.5 | 14.8 |
| TDN (%) | 79.6 | 68.2 | 78.3 | 81.1 | 82.7 |
| NDF (%) | 12.3 | 34.6 | 23.6 | 21.3 | 21.7 |
| ADF (%) | 6.3 | 23.1 | 13.9 | 11.6 | 11.7 |
| Ether extract (%) | 4.3 | 3.9 | 5.8 | 6.8 | 7.8 |
| NFC (%) | 57.0 | 39.1 | 49.9 | 52.2 | 52.3 |
| Ash (%) | 7.4 | 8.5 | 6.1 | 5.4 | 4.9 |
| Ca (%) | 1.20 | 0.83 | 0.58 | 0.63 | 0.58 |
| P (%) | 0.50 | 0.28 | 0.38 | 0.39 | 0.44 |
| Mg (%) | 0.40 | 0.36 | 0.30 | 0.27 | 0.22 |
| K (%) | 1.16 | 1.42 | 1.14 | 1.04 | 0.84 |
| Na (%) | 0.21 | 0.21 | 0.19 | 0.18 | 0.17 |
| Fe (mg/kg DM) | 156 | 424 | 203 | 148 | 127 |
| Mn (mg/kg DM) | 95.6 | 67.0 | 43.0 | 45.5 | 43.5 |
| Zn (mg/kg DM) | 141.8 | 41.1 | 32.6 | 37.2 | 75.0 |
| Cu (mg/kg DM) | 46.8 | 13.4 | 10.1 | 9.5 | 13.4 |
| NEm (Mcal/kg DM) | 0.96 | 0.76 | 0.93 | 0.98 | 1.01 |
| NEg (Mcal/kg DM) | 0.65 | 0.49 | 0.64 | 0.67 | 0.70 |

Nutrient composition is expressed on a dry matter basis unless otherwise indicated. Values for calf starter were obtained from the manufacturer; values for the total mixed rations were obtained from composite samples analyzed by wet chemistry. DM, dry matter; CP, crude protein; TDN, total digestible nutrients; NDF, neutral detergent fiber; ADF, acid detergent fiber; NFC, nonfiber carbohydrates; NEm, net energy for maintenance; NEg, net energy for gain.

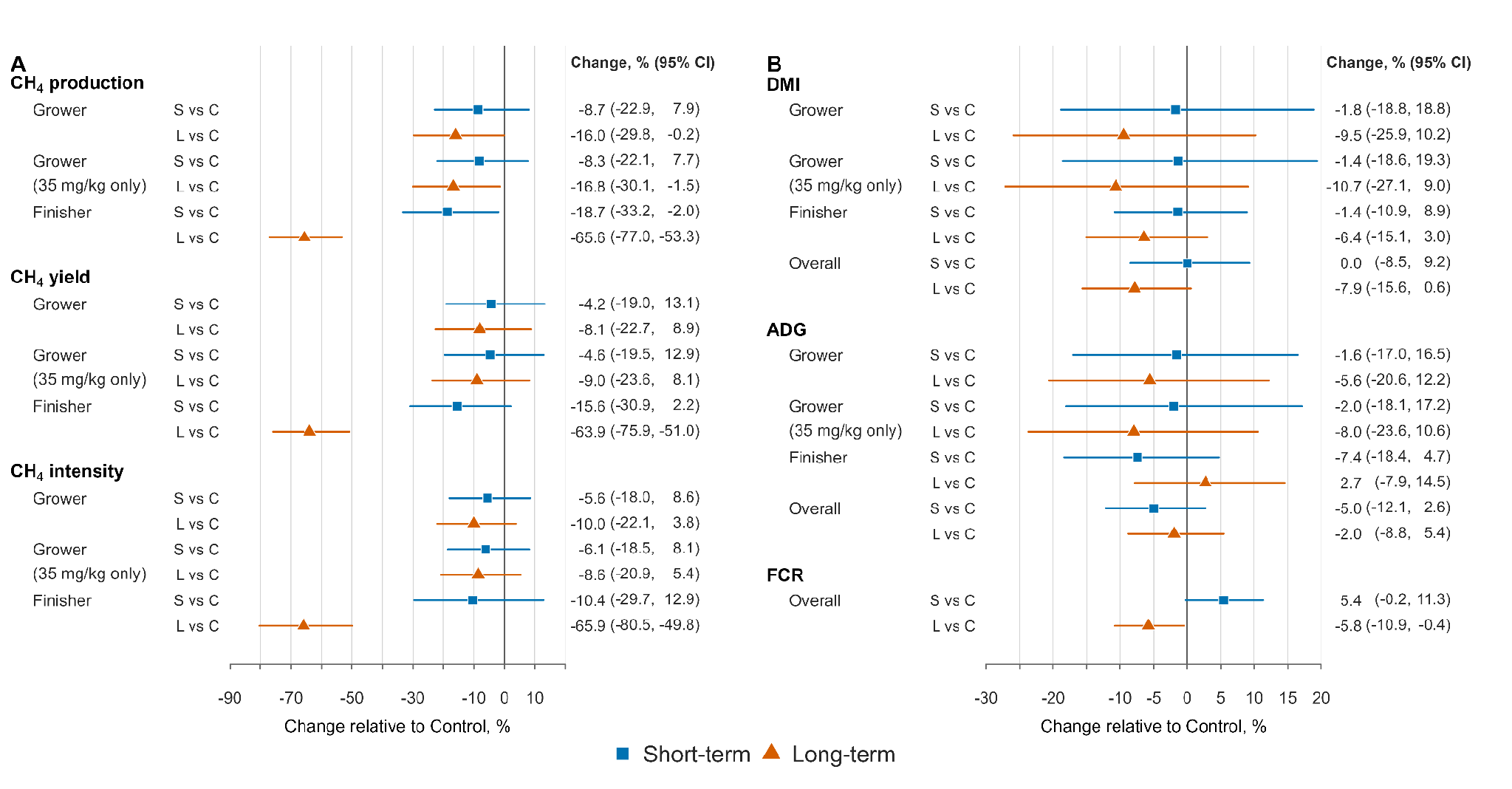

**Figure S1.** Percentage change (Tukey-adjusted 95% CI) relative to steers without bromoform (Control) of steers supplemented with bromoform from the first days of life to 85 d of age (Short-term) or from 66 d of age to slaughter (Long-term) in (A) CH4 production, CH4 yield and CH4 intensity by phase and (B) DMI and ADG by phase, and DMI, ADG and feed conversion ratio (FCR) over all the data analyzed from 86 d of age (Overall). S vs C, Short-term relative to Control; L vs C, Long-term relative to Control; Grower (35 mg/kg only), the Grower restricted to its days from the date the feeds reached 35 mg/kg.

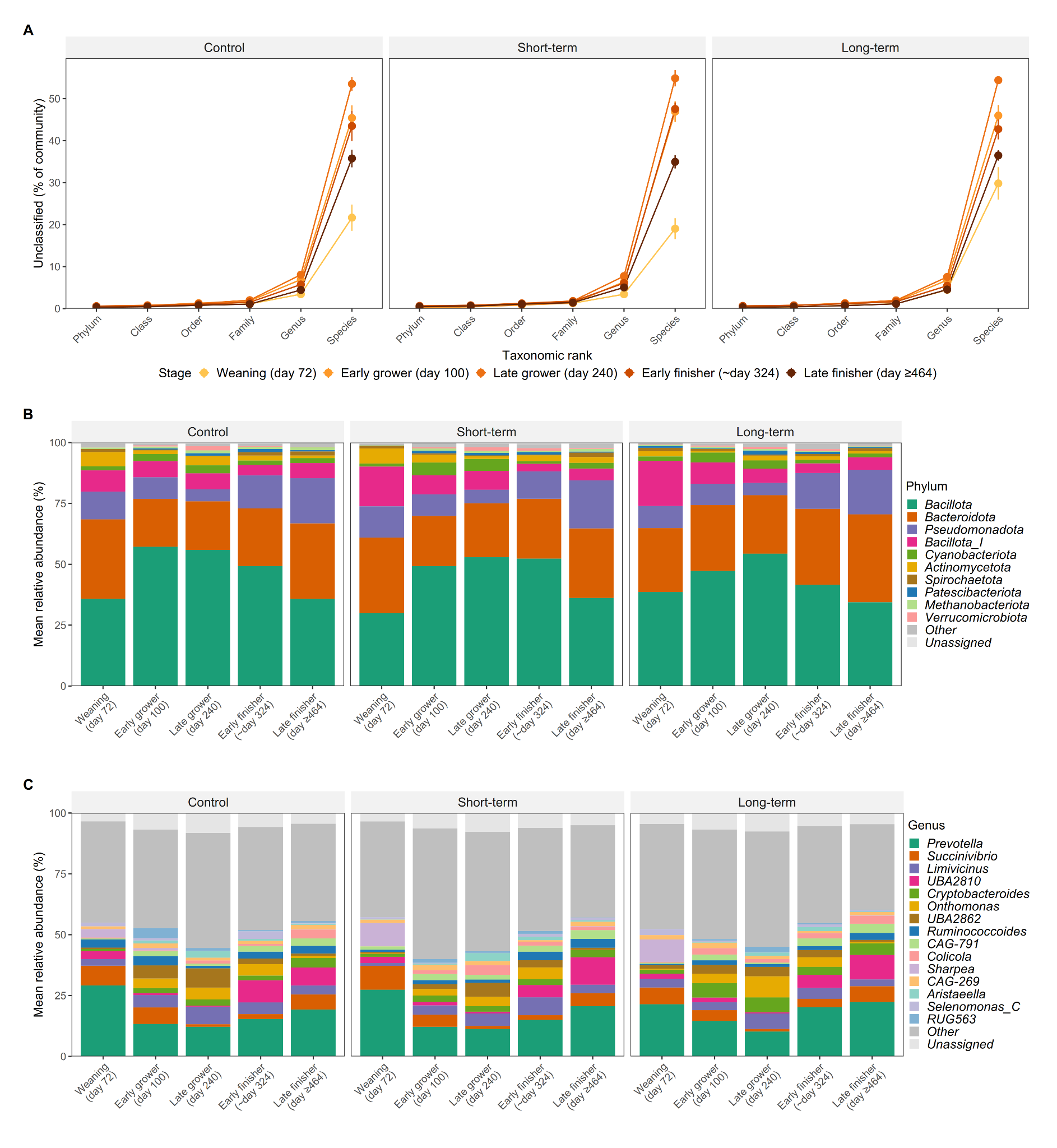

**Figure S2.** Taxonomic resolution and composition of the rumen community. A, Percentage of the profiled community not assigned at each rank, from phylum to species (mean ± s.e. across steers, by stage). B, Mean relative abundance of the 10 most abundant phyla. C, Mean relative abundance of the 15 most abundant genera. Other, remaining taxa; Unassigned, reads not classified at that rank.

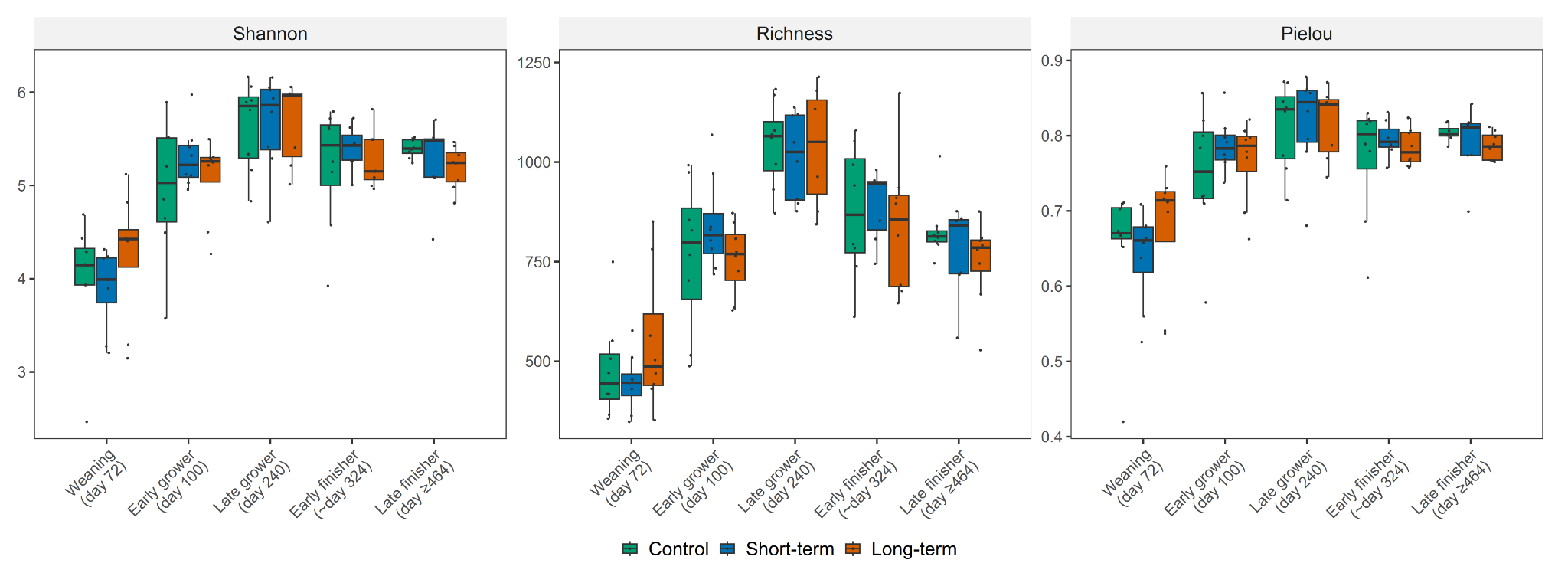

**Figure S3.** Alpha diversity does not differ between treatments. Shannon diversity, richness and Pielou evenness at OTU level. Boxes as in Fig. 2A. No treatment contrast was significant at any stage.

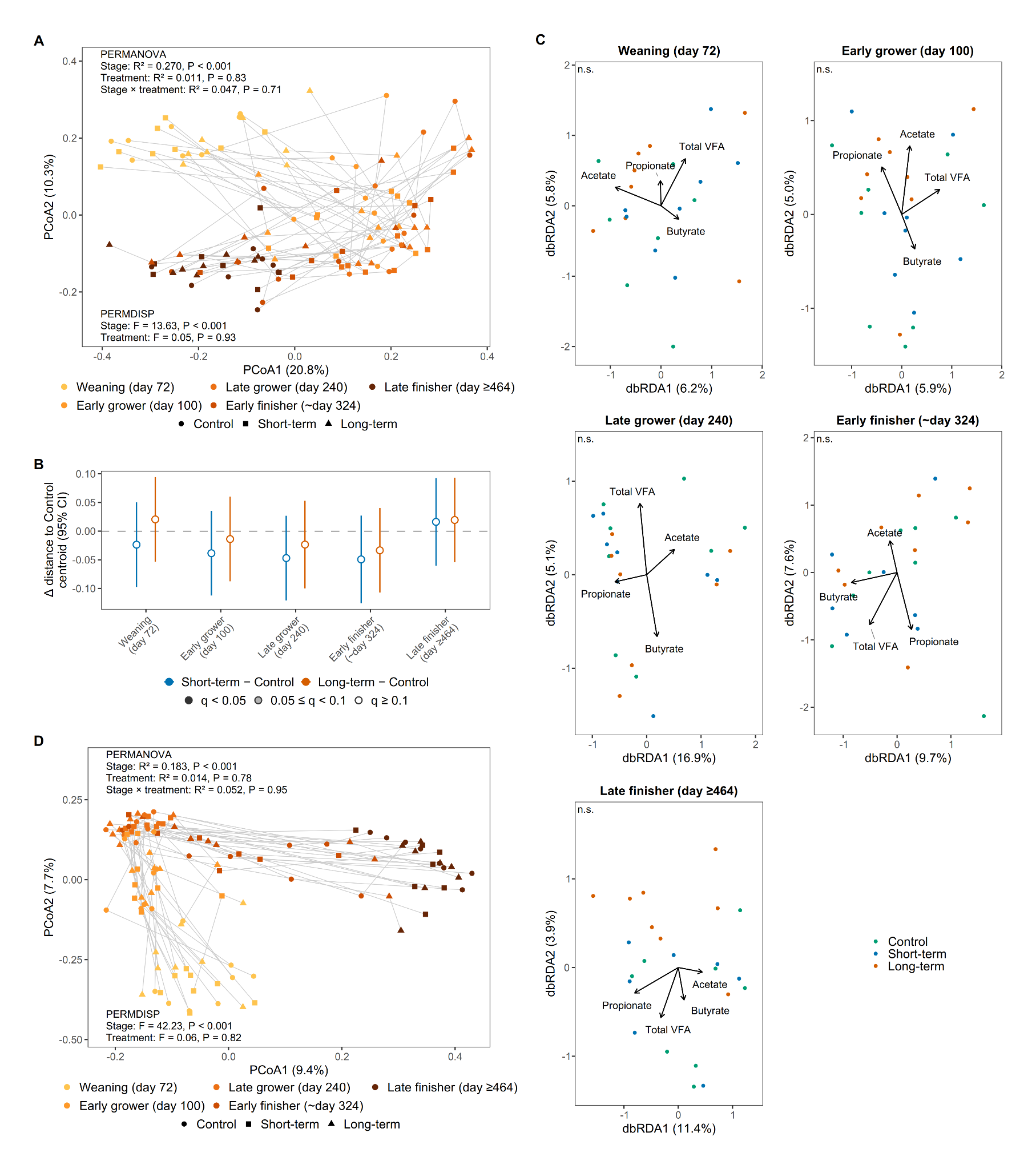

**Figure S4.** Bromoform does not change whole-community composition. A, PCoA of genus-level Bray–Curtis dissimilarities for all genera (117 samples from 24 steers), as in Fig. 2B. B, Difference in distance to the Control centroid between treated and Control steers, as in Fig. 2C. C, db-RDA of genus composition on acetate, propionate and butyrate (mol/100 mol) and total VFA (mM), standardized within stage and fitted separately for each stage. Points are steers coloured by treatment; arrows show VFA biplot scores. R² and q are given where q < 0.1; n.s., not significant. D, PCoA of OTU-level Bray–Curtis dissimilarities, as in A.

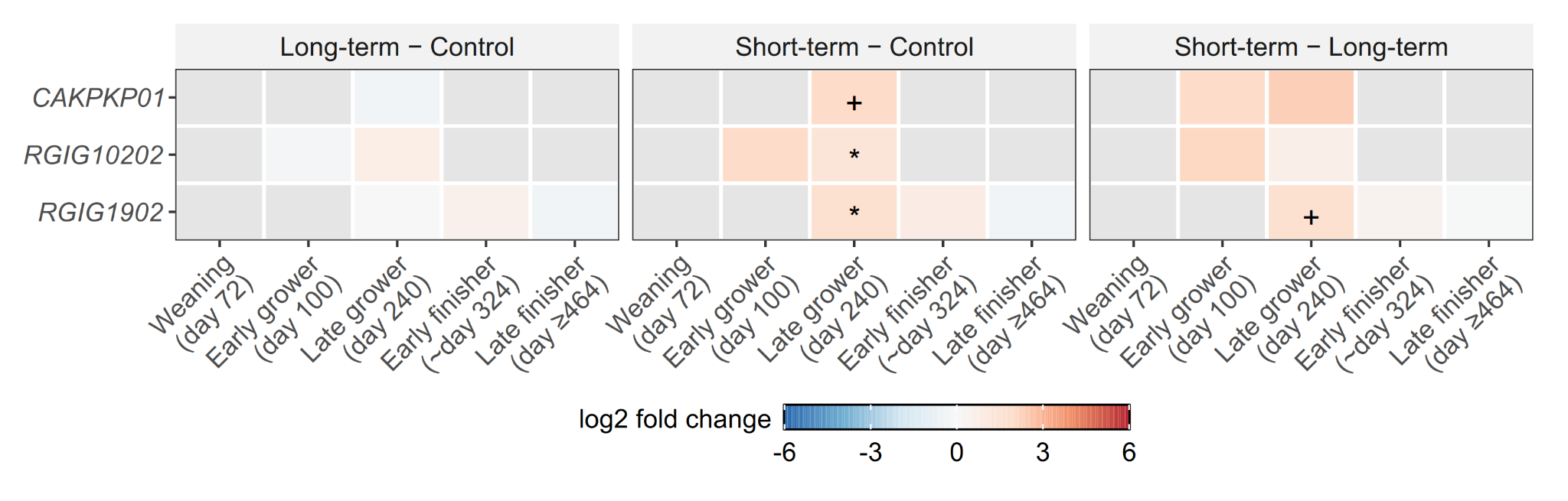

**Figure S5.** Few bacterial genera respond to bromoform. Log2 fold changes of the bacterial genera with q < 0.1 in any contrast.

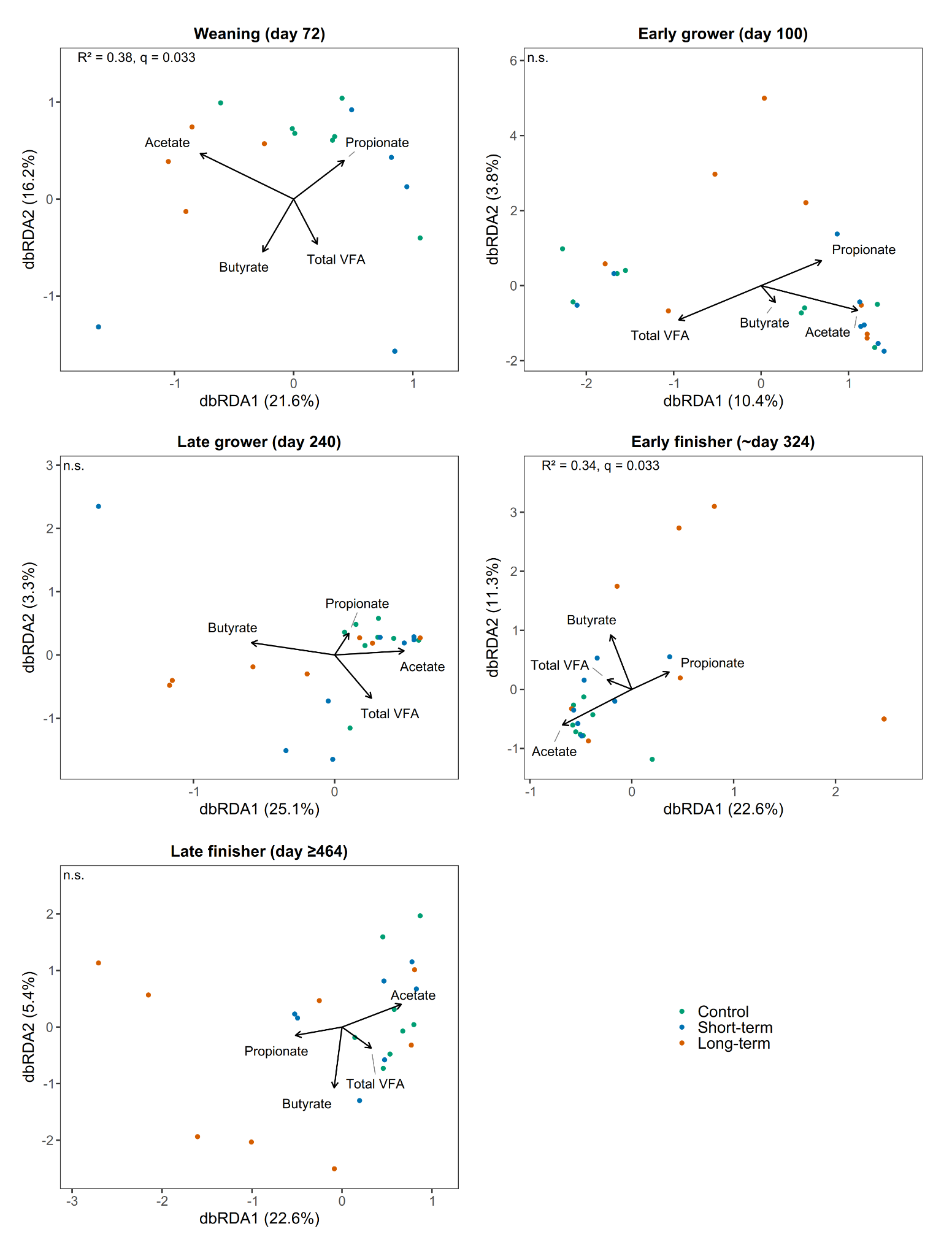

**Figure S6.** VFA profiles are associated with archaeal composition at weaning (72 d) and on the step-up ration. db-RDA of archaeal genus composition on VFA at each stage.

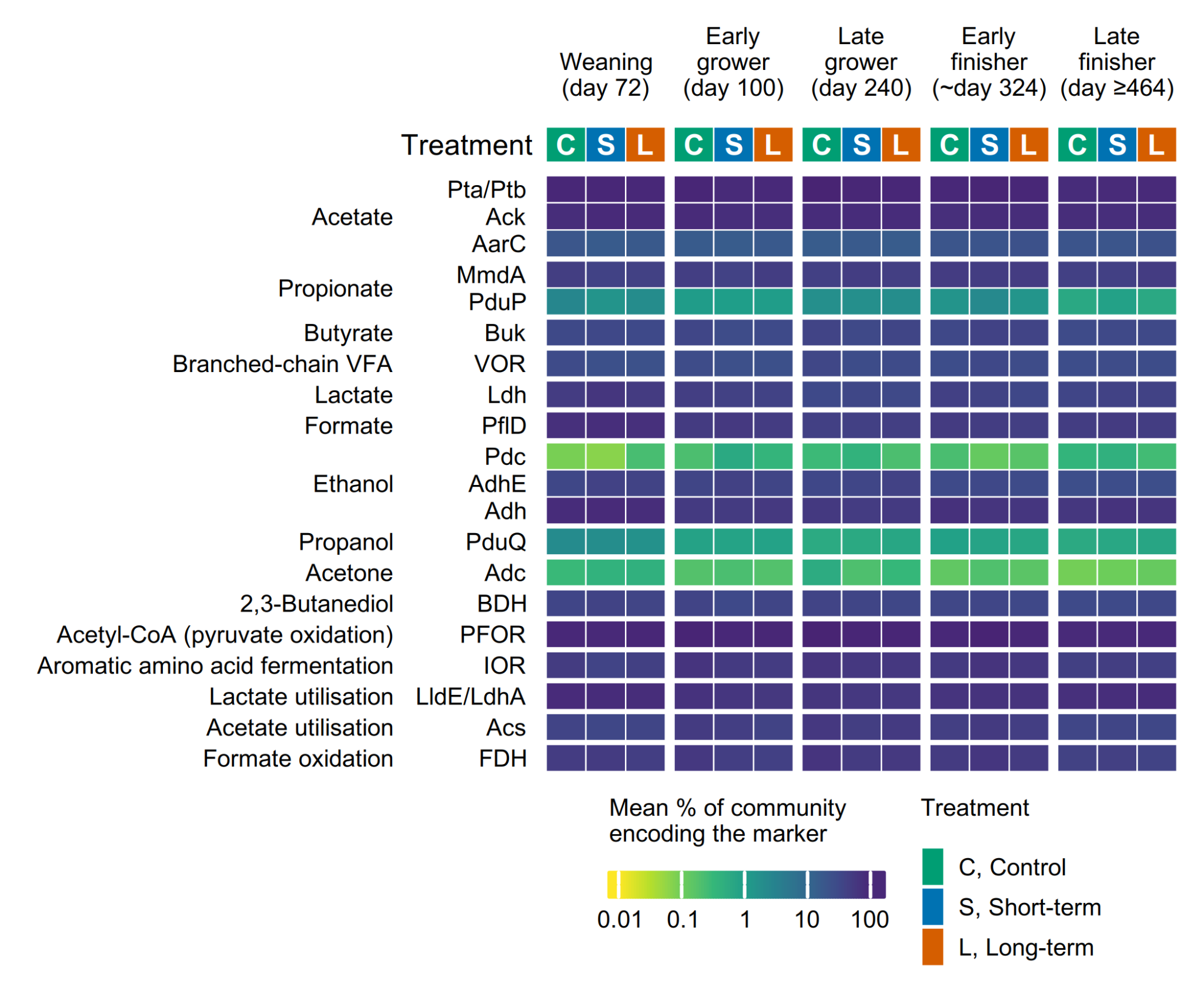

**Figure S7.** Fermentation genes do not differ between treatments. Mean percentage of the community encoding each of 20 fermentation markers, grouped by end product, by stage and treatment (C, Control; S, Short-term; L, Long-term).
